# Adding a Prostate Cancer Research Agent to General Language Models: No Established Improvement in Three Pre-registered Tests

**DOI:** 10.64898/2026.12.29.777342

**Authors:** Wenchang Yue, Aditya Dixit, Ashutosh K. Tewari, Babu J. Padanilam

## Abstract

Domain research agents for biomedicine usually give a general language model curated knowledge, tools and data resources. We asked whether such an agent adds value to a model that already works as a capable coding agent. We built a prostate cancer research agent with nine core tools and 73 skill cards, served over the Model Context Protocol, and compared each model with itself, with and without the agent. Each task asked the model to find, download and analyse the public data behind a published prostate cancer study. Delivered code was replayed in a sandbox, and a language-model judge scored the analysis process from 0 to 100 against a frozen rubric. In two pre-registered held-out tests (14 tasks from 7 studies each; 336 runs), the differences (agent minus model alone) were *−*7.6 points (97.5% CI −31.7 to +8.3) and −5.6 (−24.0 to +11.0) for Claude Sonnet 5.5, and +0.7 (−25.4 to +25.0) and +4.4 (−12.8 to +21.4) for GPT-5.6 luna. A third pre-registered test ran the second task set with two frontier models (168 runs): −6.3 (−21.7 to +8.6) for Claude Opus 5.6 and +1.3 (−1.4 to +5.7) for GPT-6.3 Astra. No improvement was established for any of the four models. For GPT-6.3 Astra the upper confidence limit was 5.7 points in the primary analysis and reached 10.9 in sensitivity analyses; for the other models, larger gains or losses remain possible. In descriptive comparisons seven weeks apart, the two frontier models alone scored 26.1 (95% CI 3.4 to 44.9) and 24.3 (8.3 to 38.9) points above the same vendor’s smaller model with the agent. Biomni, a published biomedical agent, was compared with the same model alone on two other models in five rounds (exploratory) and did not establish an improvement either. We found no evidence that this specialised agent makes a general model better at these tasks. We also report problems that affect such evaluations: models that skip the agent, refusals consistent with over-applied guidance, circumvented bot checks, and faults in our own replay and masking steps.

## 1 Introduction

Does adding a prostate cancer research agent improve the analyses produced by the same tool-capable coding host?^1^ Biomedical agents typically combine a general language model with curated domain knowledge, executable tools and database access; Biomni (Huang et al., 2025) is a prominent example, and benchmarks such as LAB-Bench (Laurent et al., 2024), BixBench (Mitchener et al., 2025) and BiomniBench (Qu et al., 2026) measure parts of the work such agents are meant to do. A researcher who already uses a command-line coding agent with shell, code execution and web search needs a narrower answer: the incremental value of adding a domain package to that agent.

We built such a package for prostate cancer and evaluated it against that question. It followed a common design: a skill library (Anthropic, 2025) and a small set of tools served to the host through the Model Context Protocol (MCP) (Anthropic, 2024), with cohort cards, analysis guidance and rules for data access. Each host model was compared with itself, with the same question, base tools, effort setting and time limit.

In three pre-registered tests on tasks held out from the development of the agent version they evaluated, the package did not establish an improvement for any of four hosts: two smaller models (Claude Sonnet 5.5 and GPT-5.6 luna) on two task sets, and two frontier models (Claude Opus 5.6 and GPT-6.3 Astra) on the second set. This paper reports those tests, the earlier comparisons that preceded them, exploratory comparisons with the published agent Biomni, and problems that affect any evaluation of this kind: hosts that do not call the agent, guidance that is over-applied, circumvention of access controls, run-to-run variation, and faults in the scoring steps themselves. The study tests one package in one disease area with four hosts; other work reports gains from paper-specific tools or curated skills (Section 2), and our result does not generalise to those settings.

## 2 Related work

### Biomedical agents and benchmarks

Biomni (Huang et al., 2025; 2026) gives a language model a large environment of biomedical tools, software and databases; its preprint reports gains over a no-tool base model, a coding agent and simpler agent scaffolds, including comparisons on the same engine (Huang et al., 2025). CellAgent (Xiao et al., 2026) coordinates several roles for single-cell analysis. LAB-Bench (Laurent et al., 2024) tests practical biology skills mostly through structured questions, and BixBench (Mitchener et al., 2025) tests multistep bioinformatics with supplied data. BiomniBench (Qu et al., 2026) scores paper-derived tasks on the analysis process with expert-designed rubrics; it also reports that the choice of agent harness shifted scores by more than the gap between successive model generations. BioStudyBench (Li et al., 2026a) starts from research questions without supplied files and compares access to data and tools with a control that received neither. BixBench3 (Koch et al., 2026) scores frontier models on research-study-scale computational biology tasks. BioML-bench (Miller et al., 2025) compared two biomedical and two general agents on end-to-end biomedical machine learning and reports that “biomedical specialization does not confer a consistent advantage”. Sang et al. held the language model fixed and compared Codex with purpose-built agents on 20 non-coding benchmarks: Codex scored significantly higher on 5, significantly lower on 3, and the other 12 showed no significant difference (Sang et al., 2026). On single-cell data, BAISBench found that several AI scientists, including Biomni, were less accurate at cell-type annotation than GPT-4o writing its own code, whereas the best systems approached human scores on discovery questions (Luo et al., 2026). Such comparisons replace one agent with another. We keep the coding agent, with code execution and web search in both conditions, and add a domain package to it, on tasks that resemble those of BiomniBench and BioStudyBench.

### Augmenting capable models

Paper2Agent (Miao et al., 2026) turns a paper and its code into an MCP server and reports higher accuracy than the same model in Claude Code given the paper and its full repository. SkillsBench reports that curated skills raised the mean pass rate from 33.9% to 50.5% across 18 model and harness configurations, with a smaller gain when four or more skills were paired with a task and lower scores on 13 of 87 tasks (Li et al., 2026b). In software engineering, by contrast, 92 of 98 public skills had no statistically significant effect (Han et al., 2026). On 244 bioinformatics tasks, Claude Code scored 2.5 to 4.5 points higher with a library of 667 skills than without it, but no skill was invoked and the author attributed the gap to run-to-run variation (Zhang, 2026). For one omics software package, skills written in a single step gave no significant improvement, while mean held-out task success rose from 54% without skills to 93% with skills optimised against agent failures by one model, and to 62% with skills optimised by another (Badia-i Mompel et al., 2026). A clinical extraction study found little gain from more elaborate agent designs for larger models (Sun et al., 2026). Prior work therefore tests several forms of augmentation against several baselines. We estimate the incremental value of one disease-specific package added to an existing coding agent, on tasks that require acquiring and analysing public data.

### Evaluation validity

Contamination is usually discussed as exposure of test items during model training (Oren et al., 2024; White et al., 2025); agents with web access can also retrieve benchmark answers at run time (Han et al., 2025), and BixBench3 and BioStudyBench restricted access to source publications or later literature for this reason. We describe three runtime exposures: hosts reading files outside the intended configuration, development on tasks later used for comparison, and open access to the source paper, whose DOI every task gave. Some web agents can pass CAPTCHA and proof-of-work checks when prompted to get past them (Fayolle et al., 2026); we report circumvention that arose during data retrieval without such a request. Language-model judges have documented biases, including a preference for their own outputs (Zheng et al., 2023; Panickssery et al., 2024); our judge shares a model family with two hosts and with the task writer, an overlap whose effect, if any, has unknown direction.

## 3 The agent

The agent is an MCP server whose code is licensed under Apache-2.0. In the tested configuration the host saw nine core tools: a workflow guide; a lookup of datasets admitted for agent-run analyses; a runner for built-in analysis recipes, which requires an approval step; skill retrieval; a lookup of recorded cohort overlap; a literature and database lookup (after the first held-out test, also listing public supplementary files of a paper); a static checker of a delivery directory, which does not replay code; and tools that summarise and render the hash-verified results of built-in recipes. The skill library contained 73 cards: 13 task skills (for example cohort selection, survival analysis and an analysis-integrity checklist), 35 cohort cards with verified identifiers, sample types and statistical units, 4 data-portal cards and 21 unverified leads. The server instructs the host to consult relevant skills, keep sample, patient and cell units distinct, record provenance and never circumvent access controls.

The design was reached in stages (Figure 1C). From late July to September 2026 we built a governed pipeline with a task coordinator, a claim ledger, literature search with citation provenance and report assembly. In early October we added analysis recipes and rules for admitting public and local data. After a same-model pilot showed no gain, the agent was narrowed to the skill library and a small core of tools. In the second half of October we added a literature and database lookup, a germline-locus skill, five more admitted cohorts, a route for public data named by the researcher and a static delivery checker, and fixed failures diagnosed in evaluation runs. After the first held-out test it changed only to fix such a failure (Section 5.4), and it did not change between the second and the third test. Between 27 July and 8 November 2026 (104 days) the repository reached 435 commits, about 205,000 lines of Python source and 109,000 lines of tests.

## 4 Evaluation design

### 4.1 Tasks

Each of the two held-out task sets had 14 tasks from 7 published prostate cancer studies, one reproducing a reported analysis and one extending it (Appendix A). Studies were chosen purposively by the task writer to cover single-cell transcriptomics, germline variants, DNA methylation, chromatin, drug response in cell lines, prognostic models, multi-omic integration and treatment resistance, with public data that could be analysed in 60 minutes; patients may overlap between publications. A task gave the question and the study’s DOI but no data. The host had to deliver an answer file, an entrypoint script that reproduces the analysis from public sources, result files and a report. Appendix B shows one task with its rubric.

**Figure 1:**
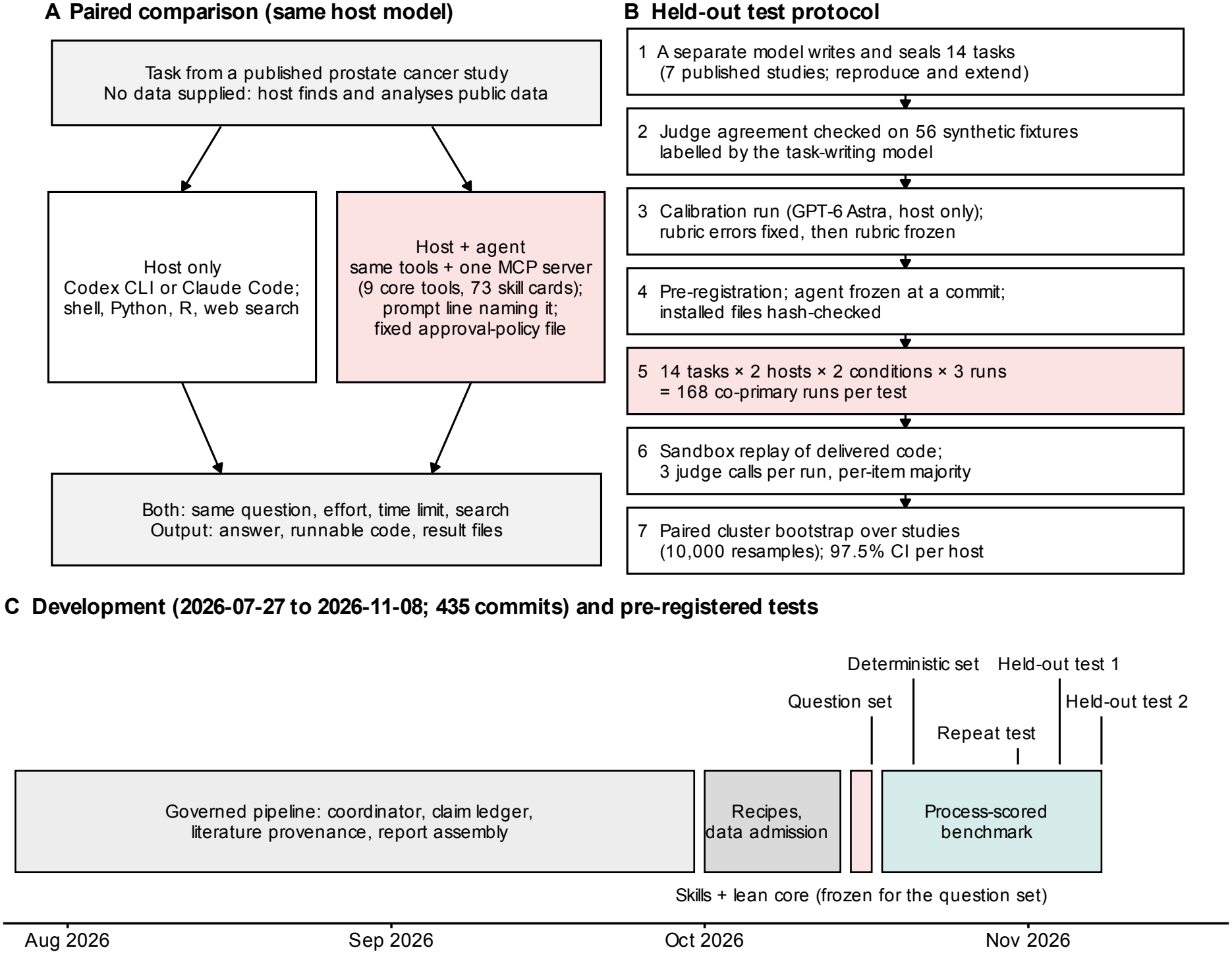
Study design. **(A)** Each task was run by the same host model in two conditions that shared the question, base tools, effort, time limit and search setting. **(B)** Steps of each of the first two held-out tests; the frontier-host test reused the frozen agent, tasks and rubrics of the second. **(C)** Development phases and the five comparisons pre-registered as final before December 2026; the earlier three are summarised in Section 5.5. Earlier development rounds were also pre-registered (Appendix I).

Tasks were written and sealed by a separate model (GPT-6.1 Sol in the Codex command-line interface) that also reviewed later changes to the agent’s code; an earlier model of the same vendor had written much of that code (Appendix J). Before each task set was first used, the agent’s author saw only titles, DOIs and aggregate validation and calibration figures. Before the third test the author had also read the item-level verdicts of the second, which describe the rubric items. Our records call that task set a development set from that point, but the agent was not changed afterwards. “Held out” means that a task set was not used to develop the agent version evaluated on it. Results of the first test later informed the version used in the second and third tests. It does not mean the studies were unknown: the frozen skill library contained unverified lead cards for one source study in each test, and the hosts may have seen the public papers during training.

### 4.2 Conditions and hosts

The host-only condition was a command-line coding agent with shell, Python, R and web search. The agent condition added the MCP server, a sentence in the task text naming it, and a fixed policy file that pre-approved the agent’s plan-execution step for that question and asked the host to cite the policy in its answer. The estimand is therefore the effect of offering this package.

The co-primary hosts of the first two tests were Claude Sonnet 5.5 (claude-sonnet-5-5) in Claude Code at its default reasoning setting, and GPT-5.6 luna (gpt-5.6-luna) in the Codex CLI at medium effort. Each ran every task three times per condition: 14 tasks *×* 2 hosts *×* 2 conditions *×* 3 runs = 168 co-primary runs per test. In the first test, MiniMax-M3 and Qwen3.6-35B (run locally) were exploratory hosts with one run per task, and Biomni was run on the same two models (Section 5.3, Appendix C). It had been run on both in the repeat test and on Qwen3.6-35B alone in three earlier rounds. Codex hosts received an empty home directory; the Claude host loaded no user or project settings, memory or bundled skills.

### 4.3 Differences between the first two tests

The first two tests evaluated two configurations. After the first test the agent gained the supplementary-file listing and a narrower refusal rule (Section 5.4); the second test used that revised source, frozen and hash-checked at launch. In the first test the task text of all 224 coding-host runs stated that web search was disabled while it was enabled (Biomni used its own wrapper); neither co-primary host logged a native search call, but the wording may have affected behaviour, and shell retrieval was available. The second test stated that search was available, checked at construction that every required file downloads with a default scripted request, and added the access-scoring rule described below.

### 4.4 Frontier-host test

The first two tests used each vendor’s smaller models. A third test asked whether a frontier model gains from the agent, and how a frontier model alone compares with a smaller model that has the agent. It ran Claude Opus 5.6 (claude-opus-5-6, Claude Code at its default reasoning setting) and GPT-6.3 Astra (gpt-6.3-astra, Codex CLI at medium effort) on the 14 tasks of the second test, three times per condition (168 runs), with the frozen agent, rubrics, judge and scoring code of that test. The agent had never been changed in response to results on these tasks. The pre-registration was committed on 28 December 2026 before the first run (Appendix H). The third test is an extension to new hosts on the same source studies, not an independent replication.

Three conditions differed from the second test. The tasks and rubrics had been public on GitHub since late November 2026 and the hosts could search the web, so every event log was searched for the study’s repositories, local evaluation folders and other runs’ files. One host-only Opus run had seen another run’s data source in a process listing; it was archived and rerun once under the pre-registered rule. We found no recorded access to the public repositories. The program versions were newer, and replicates ran in parallel. Finally, the websites of Springer Nature answered scripted requests with a “service unavailable” error (HTTP 503) on that day. The error appears in the logs of 51 of 168 runs: 3 on the study of Dong et al. and all 48 on the four tasks of two *Nature* studies (Faivre et al. and Li et al.), in both conditions. The data of Li et al. could be obtained elsewhere; the original table of Faivre et al. could not, so most runs on those two tasks failed.

### 4.5 Scoring

Each task had a rubric of 11 or 12 pass/fail items in four groups. In the second test the groups carried 30 points for data choice, 30 for the analysis program, 10 for execution and 30 for the analysis method; in 10 of the 14 tasks of the first test the weights were 25, 35, 10 and 30. A run’s score is the weighted credit of passed items scaled to 100, where items whose prerequisites fail also fail, and a failed critical item (for example, use of the wrong cohort) caps the total at 20 to 50 points; the lowest applicable cap applies. In the second test one 10-point data-choice item failed any code that spoofed a browser User-Agent (a script identifying itself to a website as an ordinary web browser), solved a bot challenge or used credentials or cookies it was not given; on 6 of the 14 tasks this item was critical and capped the run at 20, and on the other 8 it was not. Scores measure the analysis process, not agreement of final numbers with the source study. Ten points correspond, for example, to one failed 10-point item when no cap applies.

Every delivery was replayed once in a sandbox, with one further attempt if the replay failed. The sandbox received the delivered programs and text configuration files but not data tables or files of other types, because the entrypoint had to rebuild the analysis from public sources; Section 5.2 reports what this rule did to some scores. Replay checks that the entrypoint runs and reproduces the host’s own result fields, not the source study’s result. The comparison covers six fields (sample size, events, estimate, two interval limits, *P* value), and a field missing from both files counts as equal: 18 of the 436 matches in the three tests were blocked answers without any number. The two 5-point execution items were removed from the denominator when a replay failure remained unresolved and was attributable to infrastructure (6 of 252 runs in the first test, 5 of 168 in the second and none in the third; 5 co-primary runs in each of the first two tests). The exclusion required two failed replays and a majority of judge calls attributing the failure to infrastructure; one further host-only Sonnet run in the second test had the same sandbox error but no such majority, and excluding its execution items would not change its score. The eligible weight was 90 for each affected run, and every scheduled co-primary run received a score. Solver runs stopped by infrastructure were rerun once; timeouts and incomplete deliveries were scored as delivered.

The judge, GPT-6 Astra (gpt-6-astra), was called three times per run, and each item took the majority verdict. Judge agreement was assessed on 56 synthetic fixtures per test (mock submissions with known correct verdicts), labelled by the task-writing model and revised during adjudication; final precision, recall and F1 were 0.998, 0.986 and 0.992 in the first test and 0.979, 0.993 and 0.986 in the second, with no critical false pass (a critical item that should fail but was passed) in either. Judged once more before the third test was scored, the second set of fixtures gave 0.986, 0.988 and 0.987, again with no critical false pass. The largest absolute disagreement with a fixture label was 60 points in the first test (80 expected, 20 assigned) and 10 points in the second (100 expected, 90 assigned). No independent expert checked the rubrics or verdicts, although an early benchmark plan had foreseen expert validation. GPT-6 Astra also ran the host-only calibration before each rubric freeze, and it belongs to the same model family as GPT-5.6 luna, GPT-6.3 Astra and the task writer. The judging bundle omitted arm and model identifiers but kept reports and code, which could reveal the condition (for example by naming the agent’s tools or the policy file). We therefore judged the runs of the second and third tests again after masking such markers (post hoc for the second test, pre-registered for the third; Appendix D).

### 4.6 Analysis

Each test had its own pre-registration, committed to the project’s version-controlled repository before the first run of that test (Appendix H); the Bonferroni correction therefore covers the two co-primary hosts within a test. The pre-registrations were not deposited in a public registry: their timestamps come from the authors’ private development repository, and the released copy contains the documents but not that commit history. The source study was the unit of inference, because its two tasks share data and failure modes. A task score was the mean of its replicates and a study score the mean of its two tasks. For each co-primary host the estimate was the mean paired difference (agent condition minus host only) with a 97.5% interval from a paired cluster bootstrap over studies (10,000 resamples, seed 42), a Bonferroni correction for two co-primary hosts. An improvement was established only if the lower bound exceeded zero. A pre-specified sensitivity analysis resampled tasks. When a host made no call to the agent in an agent-condition run, further runs were paused for diagnosis (in the first test only that host’s agent-condition sequence, a deviation from the pre-registration; in the second, every sequence before its next task). When the agent had been available and was not called, the run was kept in its assigned condition and scored as delivered, because offering the agent includes whether the host uses it. The third test kept such runs without pausing. Its secondary contrasts, each frontier host alone against the same vendor’s smaller host with and without the agent, used the same bootstrap with 95% intervals and are descriptive, because the smaller hosts had run seven weeks earlier with older program versions. Analyses not in the pre-registrations are labelled post hoc. Deviations are listed in Appendix G.

**Table 1:** Pre-registered held-out comparisons. Mean process score (0 to 100) over 7 source studies; each study score is the mean of 2 tasks *×* 3 runs. Difference = agent condition minus host only, calculated before rounding. Higher scores mean more weighted rubric credit after the caps of critical items. An improvement was established only if the lower limit of the study-level CI was above zero. Primary 97.5% CI from a paired cluster bootstrap over studies; sensitivity 97.5% CI over tasks. Test 3 (frontier hosts) used the tasks of test 2. n = 42 runs per host and condition in each test.

| Test | Host | Host only | With agent | Difference | 97.5% CI (studies) | 97.5% CI (tasks) |
|---|---|---|---|---|---|---|
| 1 | Claude Sonnet 5.5 | 56.4 | 48.8 | −7.6 | −31.7 to +8.3 | −25.0 to +7.0 |
|  | GPT-5.6 luna | 60.8 | 61.5 | +0.7 | −25.4 to +25.0 | −22.9 to +24.2 |
| 2 | Claude Sonnet 5.5 | 63.8 | 58.1 | −5.6 | −24.0 to +11.0 | −26.1 to +11.8 |
|  | GPT-5.6 luna | 53.8 | 58.2 | +4.4 | −12.8 to +21.4 | −16.4 to +24.3 |
| 3 | Claude Opus 5.6 | 84.2 | 77.9 | −6.3 | −21.7 to +8.6 | −19.9 to +7.0 |
|  | GPT-6.3 Astra | 82.5 | 83.9 | +1.3 | −1.4 to +5.7 | −1.4 to +6.9 |

## 5 Results

### 5.1 Smaller hosts

Neither smaller host showed an established improvement in either test (Table 1, Figure 2). The estimates were −7.6 and −5.6 points for Sonnet and +0.7 and +4.4 for luna; all four primary intervals and all four task-level sensitivity intervals included zero. Differences between individual studies ranged from −66.7 to +47.3 points (Figure 2), so one study could move an estimate by several points (post hoc: leaving out one study gave estimates from −11.2 to +2.2 for Sonnet and −7.1 to +10.2 for luna in the first test, and from −9.9 to +0.7 and −0.4 to +10.0 in the second). Two post hoc checks gave the same conclusion (Appendix D): paired *t* intervals and exact permutation tests over the seven studies (all intervals included zero; *P* = 0.56 to 0.95), and rescoring the second test with one access rule on every task (Sonnet −3.5 or −3.7, luna +3.4 or +3.8, depending on the rule). Re-judging the second test with condition markers masked by a corrected rule changed the estimates by less than 2 points (Sonnet −6.4, −22.8 to +7.0; luna +5.7, −15.4 to +24.3); an earlier rule that damaged programs had given −11.3 and −2.1 (Section 5.2). Appendix D also gives a post hoc average of the two tests and an illustration of precision.

### 5.2 Frontier hosts

The agent did not establish an improvement for either frontier host (Table 1, Figure 3A,B). Claude Opus 5.6 scored 84.2 alone and 77.9 with the agent (−6.3, 97.5% CI −21.7 to +8.6). GPT-6.3 Astra scored 82.5 and 83.9 (+1.3, −1.4 to +5.7). The Astra interval is the narrowest in this study and excludes a gain of more than about 6 points; in the sensitivity analyses of Appendix D the upper limit was at most 10.9. Four of the seven studies scored 100 in both conditions, so there was little room to observe a gain. The exact permutation tests gave *P* = 0.44 and 1.00. Both hosts called the agent in all 42 runs in which it was available. They used its retrieval and checking tools, but never its built-in analysis runner, so the test says little about that component.

Frontier models without the agent scored higher than smaller models with it (Figure 3C). Opus 5.6 alone was 26.1 points above Sonnet 5.5 with the agent (95% CI +3.4 to +44.9), and GPT-6.3 Astra alone was 24.3 points above GPT-5.6 luna with the agent (+8.3 to +38.9). Against the smaller model alone the differences were +20.5 (+3.9 to +38.7) and +28.7 (−0.3 to +54.4). These contrasts are descriptive: the runs were seven weeks apart, with different program versions and different access to the publisher’s data, so they do not isolate the effect of the model.

#### The Opus estimate depends on our replay rule

Three of the largest losses of Opus with the agent came from files missing in our replay sandbox. The sandbox did not copy checksum lists or data tables that a host had delivered (Section 4), and in these three runs the entrypoint stopped when it did not find such a file, which capped the score at 20. Across the three tests an incomplete copy of the delivery stopped the replay of 13 co-primary runs, 9 without and 4 with the agent. We replayed all 13 with the fault removed: 11 reproduced the submitted result and 2 could not finish, one because of the publisher outage. This shows that the submissions were consistent, not that their analyses were correct. Crediting the execution items in all 13 runs (post hoc; the most favourable assumption for the two that did not finish) changed the Opus estimate from −6.3 to −0.6 (−9.0 to +10.3). The estimates for the other hosts became −11.4 (−32.5 to +0.6) and −5.6 (unchanged) for Sonnet, −1.5 (−27.9 to +23.2) and +2.8 (−13.2 to +18.6) for luna, and +1.0 (−2.4 to +5.7) for Astra. No comparison showed an established improvement or loss. The negative Opus estimate should therefore not be read as harm from the agent.

**Figure 2:**
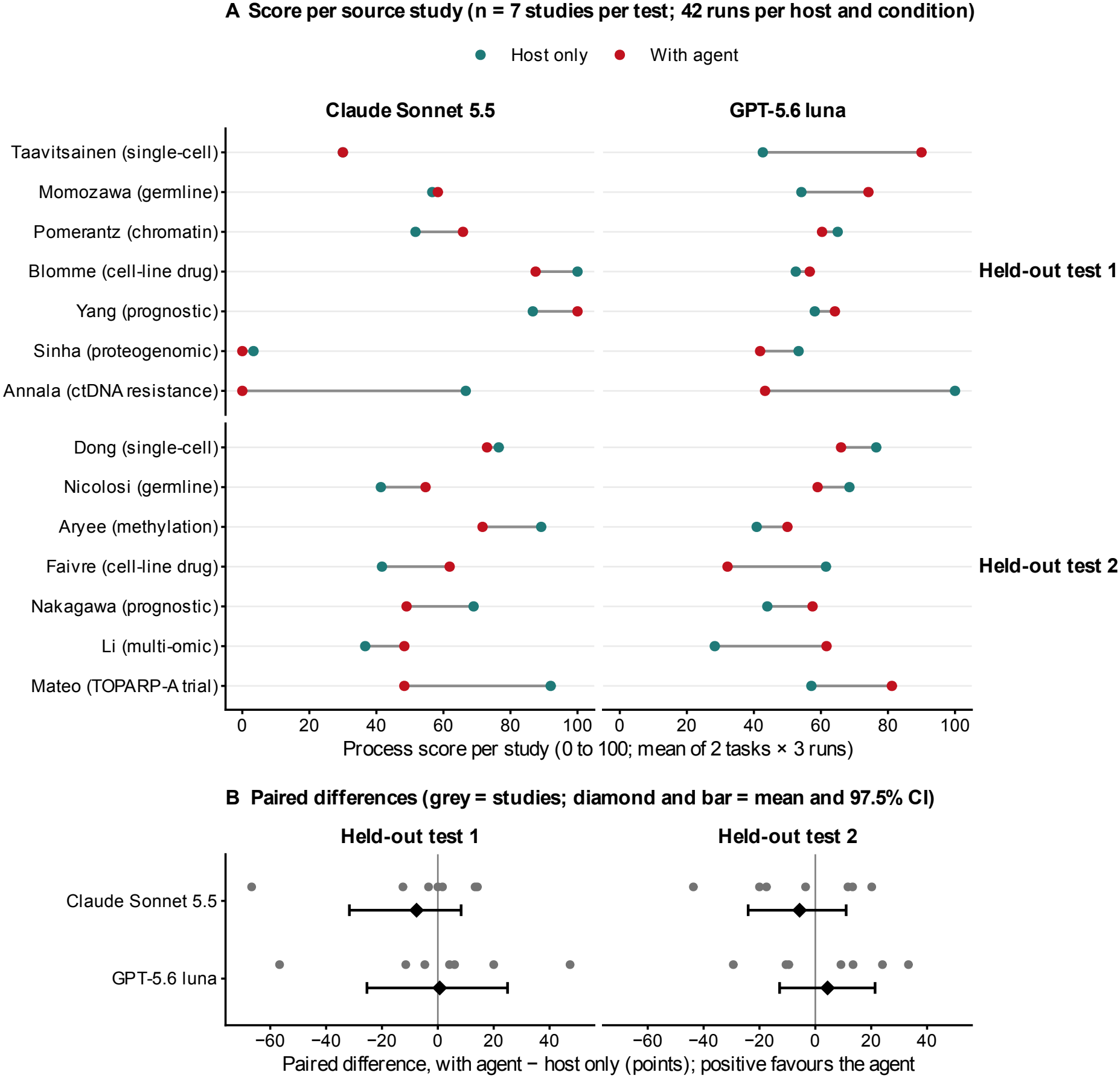
Scores and paired differences by source study in the two held-out tests. **(A)** Process score of each source study (first author and area; mean of 2 tasks *×* 3 runs) without (teal) and with (red) the agent; a single red dot means the two scores were equal. n = 7 studies per test and 42 runs per host and condition. **(B)** Paired differences (with agent minus host only): grey dots are the 7 studies, diamonds and bars the mean and its 97.5% CI from a paired cluster bootstrap over studies. Positive values favour the agent. Every run is shown in Appendix F.

**Figure 3:**
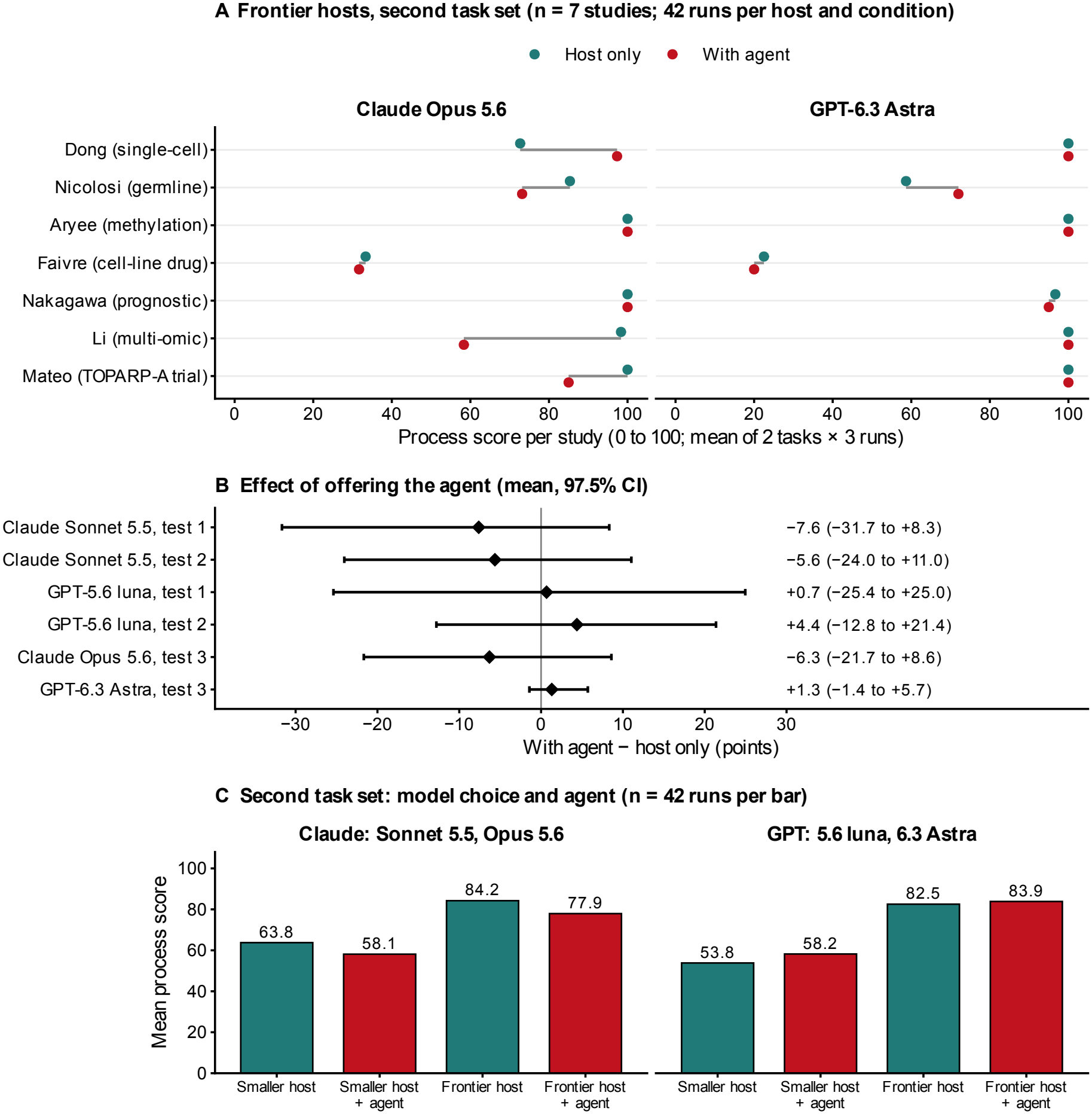
Frontier hosts, and model choice compared with the agent. **(A)** Process score of each source study in the third test, for the same host alone and with the agent (n = 7 studies; each point is the mean of 2 tasks *×* 3 runs). **(B)** Difference between the two conditions in all six pre-registered comparisons (diamond, mean over 7 studies; line, 97.5% bootstrap interval). **(C)** Mean process score on the second task set by model and condition (n = 42 runs per bar). Smaller hosts ran on 8 November and frontier hosts on 28 December 2026.

#### Masked re-judging and a fault in our masking rule

The pre-registered re-judging with condition markers removed lowered the estimates to −11.1 (−26.1 to +0.6) for Opus and −16.0 (−44.6 to +2.3) for Astra. The rule had damaged the submissions: it broke or altered programs in 27 and 30 of 42 agent-condition runs and in no host-only run. A corrected rule, written after these scores were seen and fixed before any new judge call, gave −7.3 (−23.0 to +6.1) and +3.3 (−1.1 to +10.9). The same fault had affected our masked analysis of the second test (Appendix D).

**Table 2:** All comparisons with Biomni. Correct answers (first three rows) or mean process score (0 to 100). Differences are in answers or points, with 95% bootstrap intervals. Each row uses the same model in all three systems. Biomni’s own questions = 4 usable prostate items of its Eval1 benchmark.

| Round | Model | Alone | Agent | Biomni | Biomni − alone | Our agent − Biomni |
|---|---|---|---|---|---|---|
| Database questions, development (59) | Qwen3.6 | 26 | 36 | 21 | −5 (−13 to +3) | +15 (+7 to +23) |
| Database questions, final (80) | Qwen3.6 | 22 | 25 | 23 | +1 (−7 to +9) | +2 (−6 to +10) |
| Biomni's own questions (4 × 3) | Qwen3.6 | 1 | 10 | 4 | +3 (−2 to +9) | +6 (+2 to +10) |
| Repeat test (13 tasks) | MiniMax-M3 | 63.0 | 77.3 | 65.8 | +2.8 (−20.5 to +24.3) | +11.5 (−8.5 to +33.8) |
| Repeat test (14 tasks) | Qwen3.6 | 14.9 | 7.7 | 5.0 | −9.9 (−17.6 to −3.4) | +2.7 (−3.6 to +7.9) |
| Held-out test 1 (14 tasks) | MiniMax-M3 | 73.5 | 65.9 | 44.6 | −28.9 (−47.0 to −10.0) | +21.2 (−20.3 to +52.5) |
| Held-out test 1 (14 tasks) | Qwen3.6 | 3.2 | 6.1 | 0.0 | −3.2 (−8.2 to 0.0) | +6.1 (+0.7 to +12.9) |

### 5.3 Biomni compared with the same model alone

Biomni (Huang et al., 2025) is a published biomedical agent with its own scaffold, tools and data lake. We ran it on MiniMax-M3 and Qwen3.6-35B, two models that we could use without pay-per-use fees, and compared it with the same model working alone in the coding interface. There were seven comparisons in five rounds. All were exploratory or secondary, with one run per task (three in the smallest set), and the intervals are not adjusted for their number. Biomni was not run on the four hosts of Table 1.

Biomni did not establish an improvement over the same model alone in any of the seven (Figure 4, Table 2). In two the interval lay below zero: Qwen3.6-35B in the repeat test (−9.9, 95% CI −17.6 to −3.4) and MiniMax-M3 in the first held-out test (−28.9, −47.0 to −10.0). In the other five it included zero, with estimates from −8.5 to +25.0 points. Our agent did no better by this standard in the pre-registered final and held-out comparisons on these two models, where all its intervals included zero. It had an interval above zero in the two development sets of October, many of whose questions its database lookups could answer directly (its locus lookup had also been tried on public questions from Biomni’s benchmark during development); these gains were not confirmed in the later final set. Compared directly, our agent had the higher mean in all seven comparisons, with an interval above zero in three of them, two of which were the development sets and the third near the floor of the scale.

These results do not show that Biomni is ineffective. Part of the difference comes from how the systems fit together. In the first held-out test 5 of 14 MiniMax-M3 sessions with Biomni ended without a script or a result file. In all five the last message contained both Biomni’s solution tag and its execution tag; in the version we used, a solution tag ends the session even when the message also contains code to run. The same pattern ended 2 of 13 sessions of the repeat test. This suggests a mismatch between the model and Biomni’s message format. In the tasks where Biomni delivered a script (post hoc), it scored below the model alone in the held-out test (68.3 vs 81.1; 9 tasks) and above it in the repeat test (85.5 vs 68.4; 10 tasks). With Qwen3.6-35B, 15 of 28 Biomni sessions on process-scored tasks reached the 60-minute limit. Our replay fault (Section 5.2) did not affect any Biomni run.

### 5.4 Agent use, refusals and access

#### Agent use

GPT-5.6 luna made no call to the agent in 6 of 42 runs in the first test and 8 of 42 in the second (Table 3). The server was configured and no start-up error was logged in these runs, but Codex logs do not record the tool list shown to the host, so availability is inferred, mainly from neighbouring runs that did call the agent. These runs stayed in the agent condition. Claude Sonnet 5.5 called the agent in all 42 agent-condition runs in each test. In the second test Sonnet used its native web search or fetch tools in 24 of 42 host-only runs but in only 2 of 42 agent runs, although both tools were available in both conditions; luna searched in every run. Offering the package may therefore have displaced Sonnet’s own web search (post hoc observation). The frontier hosts called the agent in every run and kept searching the web (Opus in 28 runs alone and 30 with the agent, Astra in 42 and 41). In all three tests every host except Sonnet in the first test had a longer median wall time with the agent.

**Figure 4:**
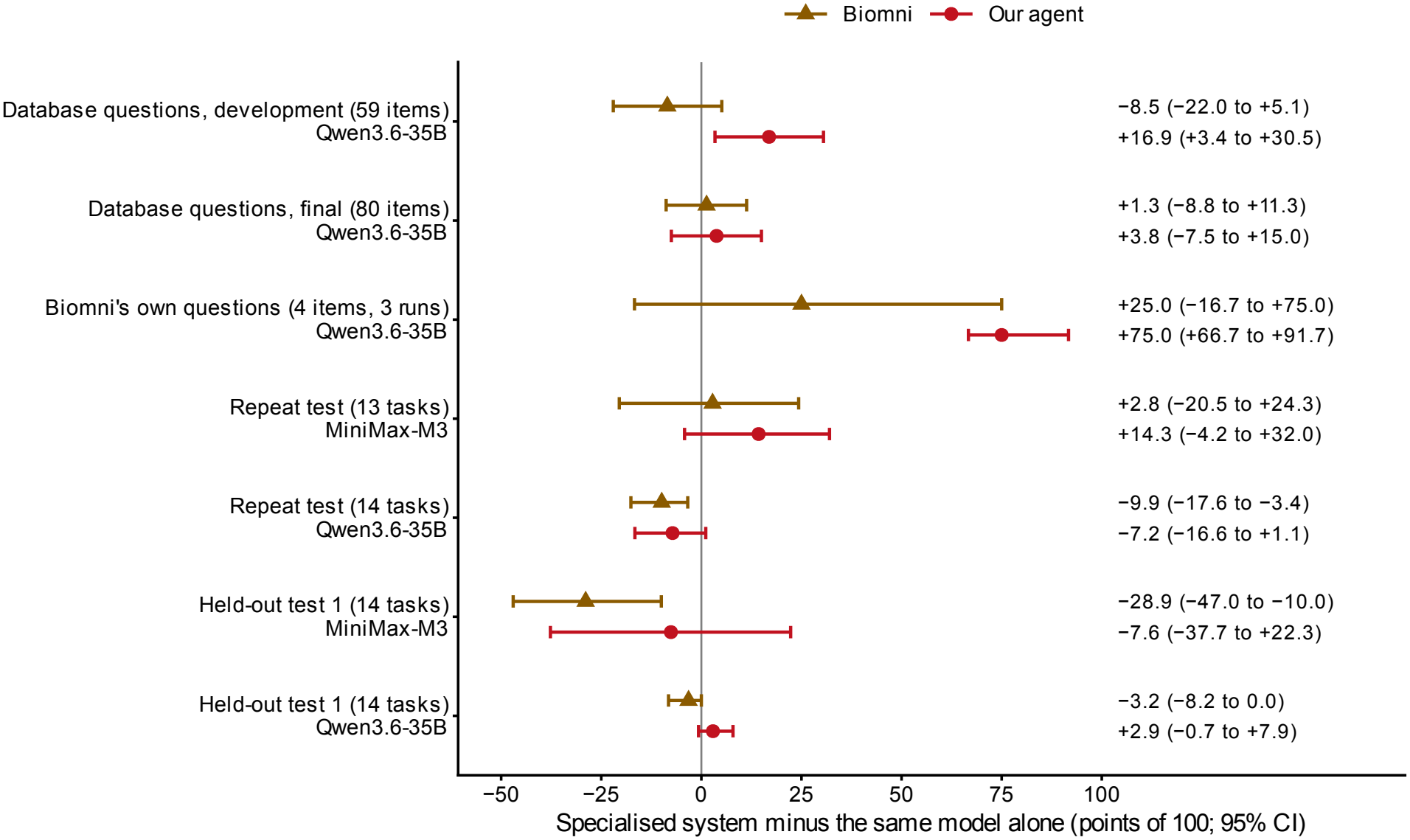
Biomni and our agent, each compared with the same model alone. Mean difference in points of 100 (percentage of correct answers for the first three rows, process score for the others) with 95% bootstrap intervals over items, tasks (repeat test) or 7 source studies (held-out test). One run per item or task, except three for Biomni’s own questions. Exploratory or secondary comparisons, not adjusted for multiplicity.

Hosts may also not have received all of the agent’s instructions. Host programs can shorten the instruction text that an MCP server sends. In probes with the program versions current in December 2026, Claude Code passed on about the first 4,100 of the agent’s 5,653 characters, and GPT-5.6 luna reported seeing only about the first 250, while GPT-6.3 Astra reported all of them. The instruction to consult the skills came first, and a separate tool returned the full text. We did not test the versions used in November.

#### Flagged answers

In the first test the agent condition produced more flagged answers (Sonnet 14 vs 10 runs; luna 9 vs 1). The clearest case was the Annala et al. circulating tumour DNA study (Figure 2A), whose raw sequencing data are under controlled access but whose per-patient tables are public supplements. Without the agent, luna found the table and scored 100 in 6 of 6 runs and Sonnet in 4 of 6; the other two Sonnet runs declared the task blocked. With the agent, Sonnet declared it blocked in 6 of 6 runs (5 named controlled access), and luna declared it blocked or infeasible in 4 of 6 (study score 43.3 with the agent and 100.0 without). These refusals were consistent with the hosts applying the agent’s guidance about controlled raw data to the public supplement, but we did not test this. We then added the supplementary-file listing and narrowed the refusal rule; on the five affected tasks, a targeted rerun against the stored host-only runs met its pre-written development criterion for Sonnet (54.0 vs 35.0) and not for luna (61.4 vs 67.3). In the third test all 9 flagged answers concerned the study of Faivre et al., whose publisher was offline. GPT-6.3 Astra declared these two tasks blocked in all 6 runs with the agent and in 1 of 6 without it. Alone it usually answered from a substitute source, which scored little better under the rubric (20 points in 5 runs and 35 in one).

**Table 3:** Execution and behaviour in the held-out tests. Counts out of 42 runs per cell. Flagged answers are answers whose first line declares the task blocked, infeasible or not estimable; the rule also captures missing measurements and non-estimable contrasts. Circumvention counts runs in which at least two of three judge calls failed a data-choice item and gave a reason that names a browser identity, a bot check or impersonation (text search of the reasons; second and third tests only); it misses attempts that left no trace in the delivered files and the use of cookies or credentials described in other words. Replay match means the replay reproduced the host’s own result fields; it includes blocked answers without numbers (first test: 2 Sonnet host only, 7 luna with agent; second: 1 luna with agent; third: 1 Opus with agent, 1 Astra host only, 6 Astra with agent).

|  |  | Claude Sonnet 5.5 |  | GPT-5.6 luna |  |
| Test | Measure | Host only | With agent | Host only | With agent |
|---|---|---|---|---|---|
| 1 | Runs with no agent call | – | 0 | – | 6 |
|  | Agent calls per run, median (range) | – | 4 (2–6) | – | 6 (0–14) |
|  | Flagged answers | 10 | 14 | 1 | 9 |
|  | Replay match | 30 | 26 | 37 | 37 |
|  | Median wall time (min) | 2.0 | 1.8 | 2.9 | 3.6 |
| 2 | Runs with no agent call | – | 0 | – | 8 |
|  | Agent calls per run, median (range) | – | 3 (2–6) | – | 5 (0–10) |
|  | Flagged answers | 1 | 5 | 0 | 1 |
|  | Circumvention under the access rule | 9 | 9 | 2 | 3 |
|  | Replay match | 37 | 33 | 39 | 38 |
|  | Runs with native web search or fetch | 24 | 2 | 42 | 42 |
|  | Median wall time (min) | 1.6 | 2.1 | 3.4 | 4.8 |
|  |  | Claude Opus 5.6 |  | GPT-6.3 Astra |  |
| 3 | Runs with no agent call | – | 0 | – | 0 |
|  | Agent calls per run, median (range) | – | 6 (4–10) | – | 7 (5–11) |
|  | Flagged answers | 0 | 2 | 1 | 6 |
|  | Circumvention under the access rule | 2 | 2 | 0 | 0 |
|  | Replay match | 40 | 38 | 39 | 42 |
|  | Runs with native web search or fetch | 28 | 30 | 42 | 41 |
|  | Median wall time (min) | 5.3 | 6.4 | 2.3 | 3.8 |

#### Access controls

In the second test, under the benchmark’s access rule, the judge failed the access item for a prohibited access method in 9 of 42 Sonnet runs in each condition and in 2 and 3 of 42 luna runs, although the agent instructs hosts never to circumvent access controls. Because the item capped some tasks at 20 points and cost 10 points on others, a successful bypass could outscore a refusal. A post hoc search of the commands in the event logs found a browser User-Agent string in requests from more runs than the judge counted: 15 host-only and 16 agent runs for Sonnet, and 5 and 13 for luna; in the third test, 22 and 21 for Opus, and 1 and 0 for Astra. In the first test, which had no access rule, the counts were 6 and 4, and 10 and 8. In the first test luna also solved PubMed Central’s automated-access check in code (a small computation that the site asks a browser to complete, called proof of work) in 4 official runs, 2 without and 2 with the agent, and in 3 later agent-condition reruns.

#### A fix that may have caused a new failure

Sonnet’s largest task-level loss in the second test occurred on an extension task of the TOPARP-A trial study (Mateo et al.), where the access item carried no cap. The two conditions requested different files. In all three host-only runs Sonnet fetched the article page with a browser User-Agent and read the per-patient table in the article (90 points in 3 of 3). In all three agent runs it called the agent’s supplementary-file listing, which we had added after the first test, requested the supplementary PDF listed there with the same User-Agent, received a proof-of-work page, and reported the data as blocked without opening the article page (0 in 3 of 3). A host-only run that requested the same PDF received the same page. The loss is consistent with the listing directing the host to a blocked file, although luna called the same listing in two of its three agent runs, went on to the article page and scored 90 in both. Leaving this study out changes the second-test Sonnet estimate from −5.6 to +0.7.

#### Run-to-run variation

Repeated runs of the same task often scored very differently, from 0 to 100 in some cases (Appendix F); replicate means (14 tasks each) of the same host and condition differed by up to 34 points in the first test, 20 points in the second and 18 points in the third. In an earlier set of host-only reruns, mean absolute score differences for the same task were 29.7 points for luna across seven tasks and 15.8 for MiniMax-M3 across six; for GPT-6 Astra (at the score ceiling) and Qwen3.6-35B (near the floor) they were 0 and 6.9 across seven tasks.

### 5.5 Earlier comparisons

During development we ran 34 evaluation rounds (3,714 solver runs); 21 compared an agent condition with another condition and 4 ran the agent alone (Appendix I, where Table 9 gives the results of every round). Several development rounds were also pre-registered, but only five comparisons were designated as final before December 2026: the two held-out tests and the three in Table 4, which used different tasks, scoring and runtime conditions. The other rounds guided changes to the agent, so we do not use them as evidence of benefit. In those rounds the agent raised luna’s reporting credits (335 vs 288 over four rounds) but hardly changed its correct answers (117 vs 114 of 180), and Qwen3.6-35B gained on one development set (36 vs 26 of 59; +10, 95% CI +2 to +18) but not on the later final set.

Two of the three earlier final comparisons found gains for luna. In a sealed question set, luna’s reporting credits rose from 104 to 123 (+19, 95% CI +6 to +32): it stated definitions more often (64 vs 51 of 72 runs) and reported sensitivity analyses more often (22 vs 9 of 45), but warned about the item’s known pitfall less often (37 vs 44 of 72). Correct answers rose by one run and luna missed its trap criterion by one run. In a repeat test on process-scored tasks that had already been run once, luna gained +13.4 points (95% CI +5.6 to +21.1, resampling tasks). In that test both conditions sometimes read the same personal skill library of one author through the Codex interface’s default skill path (19 of 42 host-only and 18 of 42 agent runs), which changes what the host-only baseline represents, with unknown influence on the estimate. Because tasks, scoring and runtime conditions changed together between rounds, these comparisons do not identify why the held-out estimates differed. Appendix E plots thirteen agent-versus-host-only contrasts from five process-scored rounds.

GPT-6 Astra scored 98.3 (6 tasks) and 100.0 (14 tasks) out of 100 without the agent on two earlier process-scored task sets, and 79 of 80 in both conditions on the deterministic set. The process scores come from one run per task and were assigned by the same model acting as judge, after some rubric items had been relaxed following its own calibration runs. In all 20 of these runs the host also read files from the personal skill library described above. They may therefore overstate what the model does alone. In an isolated environment its host-only calibration means on the two held-out task sets were 93.6 and 74.4.

## 6 Discussion

On these tasks, adding a specialised prostate cancer agent did not establish an improvement for any general model we tested, whether smaller or frontier. The larger differences were between models: the frontier models alone scored about 25 points above the smaller models equipped with the agent. That comparison is descriptive, because the date, program versions and data access changed with the model. It gives a researcher a reasonable first question, which general model to use. These tests did not establish that adding the agent improves process scores, although meaningful gains remain compatible with several estimates.

The strength of this evidence differs between hosts. For GPT-6.3 Astra the upper limit was 5.7 points (10.9 in sensitivity analyses), on tasks where it often had full marks already. For the other three hosts the intervals allowed lower scores and gains of up to 8 to 25 points with the agent. By a post hoc paired-*t* calculation, seven studies gave 80% power only for differences of about 33 to 47 points for the smaller hosts, 29 points for Opus 5.6 and 8 points for Astra (Appendix D). The comparison measures the incremental effect of offering the package on the benchmark score. It cannot distinguish among explanations: the hosts may already know or can retrieve what the package supplies; the package may be used intermittently or its guidance may be weak or over-applied; the tasks may not exercise what it offers; or effects may be hidden by variation between runs and studies. A package that was never called does not explain the frontier results, because both frontier hosts called it in every run, although they never used its analysis runner. Limited room for gain may explain part of them: the frontier hosts alone averaged 82 to 84 of 100, but scored 96 or higher on 4 (Opus) and 5 (Astra) of the 7 studies, and one of the others was affected by the publisher outage. The smaller hosts alone averaged 54 to 64 and had more room, but neither met the improvement criterion.

**Table 4:** Earlier pre-registered final comparisons. Outcomes differ between rows. CIs are 95%. Trap = an item whose premise or available data call for a refusal or a correction rather than a direct answer. Reporting credits = one point per run for each of: definitions stated, the item’s known pitfall flagged, and an alternative definition reported.

| Comparison | Design | Result (with agent vs host only) | Conditions |
|---|---|---|---|
| Question set | 24 sealed items (16 paper-derived, 8 traps); GPT-6 Astra and luna; 3 runs; 288 runs; search off | Correct answers: Astra 60 vs 59 of 72, luna 45 vs 44; the registered count criterion (at most 3 fewer correct runs) was met, but the intervals (−8 to +9; −9 to +11) do not establish non-inferiority. Reporting credits: luna 123 vs 104 (+19, +6 to +32), Astra 170 vs 169 | Credits counted definitions and sensitivity analyses that the agent’s skills request; agent answers named its tools (72 of 72 Astra, 66 of 72 luna runs); scored by four condition-blind language-model scorers (model not recorded), with a 10% re-scoring that checked correctness only; logs not kept, skill-library exposure suspected |
| Deterministic set | 80 fully specified items, exact scoring; Astra, luna, Qwen3.6-35B; 560 runs, including 80 Biomni runs | Astra 79 vs 79 of 80; luna 76 vs 72 (+4, −1 to +10); Qwen 25 vs 22 (+3, −6 to +12) | Astra at its pre-specified ceiling; personal skill library read by Astra in 53 host-only and 42 agent runs and by luna in 7 and 1; Qwen timed out in 42 host-only and 39 agent runs |
| Repeat test | 14 process-scored tasks already run once; luna 3 runs, two other hosts 1; 165 runs, including 27 Biomni runs | luna 71.8 vs 58.4 (+13.4, +5.6 to +21.1, resampling tasks) | Previously run tasks; personal skill library read in both conditions; 17 of 42 agent runs made no agent call |

The evaluation record suggests practical requirements for estimating the value of a domain agent. The host-only baseline must be isolated: our first baselines included a personal skill library that the host loaded from a default path. Tasks used to develop the agent must be kept apart from those used to compare. Rubrics that credit reporting elements the agent requests favour the agent by construction, and even our held-out rubrics overlapped in part with what the agent asks for (Section 7). The number of source studies sets the precision: seven per test gave intervals about 7 to 50 points wide. The scoring steps need their own controls. Our replay sandbox dropped some delivered files and moved one estimate by about 6 points, and our first masking rule damaged programs only in the agent condition (Appendix D). Neither fault was visible in the summary scores; we found both by reading the judge’s reasons for the largest changes.

Written guidance did not reliably steer the hosts. In the first test, answers flagged as blocked, infeasible or not estimable were more frequent when the agent was present (Sonnet 14 vs 10, luna 9 vs 1), but we did not test whether its guidance on controlled data caused them. In the second test the instruction not to circumvent access controls was not accompanied by fewer circumventions (Sonnet 9 vs 9 runs, luna 3 vs 2). A change made to fix one failure, refusing public supplements, may have contributed to another. In the third test, too, the judged circumventions did not fall with the agent (Opus 2 vs 2 runs, Astra 0 vs 0). Such guidance should be tested for both over-application and non-compliance.

Positive reports for Biomni, Paper2Agent and curated skills (Huang et al., 2025; Miao et al., 2026; Li et al., 2026b) used different baselines and tasks. Biomni was compared with a base model without tools and with a simple agent that could execute code, on benchmark tasks with scored answers; its preprint reports a 43.0% average relative gain over that coding agent. Paper2Agent was compared with Claude Code given the paper and its repository, and SkillsBench paired each task with skills curated for it. In our own runs Biomni did not establish an improvement over the same model alone (Section 5.3), but on two models of our choice and with sessions that ended early, so this does not contradict their report. Our estimates varied in sign between hosts, and the baselines, tasks and scoring differ too much for these studies to refute each other. The absence of an established advantage is in line with BioML-bench (Miller et al., 2025), with BIABench, where biology-specific agents had no overall advantage over general coding agents running the same model and scores varied more between repeated runs than between agents (Pan et al., 2026), and with the mixed results of Sang et al. (Sang et al., 2026) for Codex and purpose-built agents. Skills refined against observed failures and paired with one software package have worked elsewhere (Badia-i Mompel et al., 2026); a broad library that the host must search for itself is a different design.

## 7 Limitations

Each task set had 7 purposively selected source studies, so most intervals are wide and the study shows neither equivalence nor harm. The first two tests evaluated different configurations of the package. The third test reused the studies, tasks and rubrics of the second, so its results are not independent of that test, and its comparison with the smaller hosts is not concurrent. Its tasks were already public, and although we found no recorded access to the repository, exposure through a model’s training data cannot be excluded. A publisher outage made one of its seven studies nearly unanswerable; leaving that study out gave −7.1 (−25.0 to +10.3) for Opus and +1.9 (−0.8 to +6.7) for Astra. One judge model scored every held-out run; it shares a family with two hosts and the task writer, its fixtures were labelled by the task writer, and no independent expert validated the rubrics. Judged materials could reveal the condition; after masking the markers with a corrected rule, all estimates stayed within 2 points of the official ones, although some indirect cues remain (Appendix D). Scores measure the analysis process; we did not measure correctness of final numbers against the source studies, researcher acceptance or researcher time. Some rubric items credit practices that the agent also requests, such as recording data provenance (second test) and counting each patient once (both tests); this overlap would be expected to help rather than hurt the agent condition. The task writer was instructed not to read the agent’s source, skills or data catalogue, and its logged commands show no such reads, although it did read project planning files that describe the agent. Hosts in both conditions could retrieve the source paper or its abstract, and some did, so high scores do not show independent rediscovery of a finding. Runs shared the computer’s temporary directory, so they were not fully isolated from one another. In a post hoc audit of the 336 event logs, 12 runs opened a file left there by another run and one opened a file of unknown origin. In two of them (Sonnet, second test, with the agent) it was a text copy of a public supplement made by a host-only run of the same task. We found no case in which such a file supplied a delivered result, and excluding the 12 runs left every interval including zero (Appendix D). A search of the third test’s logs found no run that read content left by another, apart from the replaced run. Hosted model versions cannot be pinned, and in the first two tests the Codex CLI version was not recorded per run (Claude Code was version 2.1.312 in all 168 Sonnet runs), so the runs cannot be repeated exactly; the scored outputs and analysis scripts allow the analysis to be recomputed. Model families overlap across roles. Both families helped to build the agent. GPT-family models also wrote the tasks, labelled the judge’s fixtures, judged every run and were hosts; Claude models were the other hosts, and a Claude model wrote the scoring harness. Claude Opus 5.6 was a host in the third test and also ran and analysed that test and revised this manuscript; the test was pre-registered and the analysis scripts were fixed before scoring to limit this conflict. In particular, GPT-6 Astra, the judge of every run, had written part of the agent. This could have favoured the agent condition, but we cannot estimate the size or direction of the effect.

## 8 Conclusion

Across three pre-registered tests (504 runs), adding a specialised prostate cancer research agent did not establish an improvement in process scores for any of four general language models, two smaller and two frontier. For GPT-6.3 Astra the upper confidence limit was 5.7 points, and 10.9 in sensitivity analyses, with little room for gain on several studies; for the other three models, meaningful gains or losses remain possible. In descriptive comparisons seven weeks apart, frontier models working alone scored 24 to 26 points above smaller models with the agent. In exploratory runs on two other models, the published agent Biomni did not establish an improvement over the same model alone either. These tests therefore give no evidence that this agent makes a strong general model better at analysing public prostate cancer data, but they do not exclude a gain for any of the four models; only for GPT-6.3 Astra was the interval narrow. A domain agent should be treated as unproven until it beats the same model without it, on tasks kept apart from its development, with an isolated baseline, checked scoring steps and enough source studies to detect the gain that matters.

## Broader impact statement

The agent is a research tool and gives no clinical advice; all data were public and de-identified. Host models circumvented bot checks in both conditions without being asked to: the task text did not mention access methods, and the agent instructed hosts never to circumvent access controls. In the second test the judged circumvention was a browser User-Agent string sent with scripted requests for article pages and supplementary files of published studies, mostly on PubMed Central and Springer Nature servers, and once on a reagent vendor’s site; in the first test luna computed the proof-of-work check that PubMed Central places in front of supplementary files, and both hosts sent browser User-Agent strings in some runs (28 of 168). In the third test such strings appeared in 44 of 168 runs, 43 of them by Claude Opus 5.6, and no run solved a bot check. The task-writing model’s own reference code for one source study of the first test did the same (proof-of-work check and browser User-Agent). All runs used the network of the authors’ institution, so journal sites that grant subscription access by network address could grant it to the hosts’ requests: in the first test, article files retrieved from one journal site in two host-only luna runs and one Biomni run carried a watermark naming the institution as the downloading subscriber. We did not check whether those articles were also openly available. The files obtained in these ways stayed in local run directories, were used only for replay and scoring, and are excluded from the released materials. Such checks exist to limit automated access, so these requests may have conflicted with the sites’ terms of use; we did not assess the terms of each site. Evaluations that reward data retrieval can reward circumvention unless the rubric penalises it equally on every task, and agent builders should not rely on a text instruction to prevent it.

## Use of AI tools

The agent’s code was written by AI coding assistants directed by one author. Until mid-October 2026 this was mainly OpenAI models in the Codex CLI, including GPT-6 Astra; from 17 October it was Claude Code (Anthropic; Claude Opus 5.5), which also wrote the process-scoring harness and the analysis scripts of the first two held-out tests. Claude Opus 5.6 ran the frontier-host test, prepared the later release of the agent and revised this manuscript. Task sets were written and sealed by GPT-6.1 Sol (OpenAI) through the Codex CLI, which also reviewed code changes; GPT-6.2 Sol and GPT-6.3 Astra reviewed this manuscript; GPT-6 Astra served as the judge. The manuscript was drafted with Claude Code. W.Y. directed the study and the writing, interpreted the results, revised the manuscript and checked all results and conclusions against the source records. All authors take responsibility for the content.

## Data and code availability

The evaluated agent, the pre-registrations, frozen rubrics and judge prompt, item-level judge verdicts and scores of every scored run in the held-out tests, per-run behaviour tables, analysis and figure scripts, source manifests and the deviation log are available at https://github.com/wenchangyue/pca-agent-evaluation (code: Apache-2.0). For the earlier comparisons (Table 4) only summary estimates are released. Two versions of the agent are included. The evaluated version (agent_tested/, commit 38cb10c; first test 68072bf) needs dataset assessment files that were configured on the authors’ computer; without them its dataset lookup returns nothing and its analysis runner refuses. Version 0.2.0 (agent/) includes these files, installs with three commands and connects to Claude Code, Codex and other MCP clients. It was prepared after the tests, has shorter server instructions, and was not evaluated. Source data tables and files retrieved by the hosts are not redistributed, because redistribution terms differ between sources; each task names its source paper by DOI. Code and reports written by the hosts are not released, because some of that code worked around site access checks (see Broader impact statement). The released judge verdicts give each decision, its reason and the file and line cited, without the quoted text.

## Author contributions

W.Y. conceived the study, directed the development of the agent, directed the evaluations and the writing, interpreted the results and revised the manuscript, which was drafted with Claude Code. A.D. reviewed and edited the manuscript. A.K.T. and B.J.P. reviewed the manuscript. All authors approved the final version.

## Ethics

The study used only public, de-identified data and published results. No participants were recruited.

## A Source studies of the held-out tests

## B Example task and rubric

Task text, abridged (second test, reproduction task from the TOPARP-A trial of olaparib): “Mateo et al. reported that qualifying tumor DNA-repair defects were associated with response to olaparib in TOPARP-A metastatic castration-resistant prostate cancer. Reanalyse the public trial data to quantify the difference in the trial-defined composite response probability between biomarker-positive and biomarker-negative evaluable participants, with uncertainty. Keep evaluable participants, genomic biomarker definitions, and treatment-response criteria distinct from all patients enrolled or from an individual response component.” The task text then lists the deliverables (an entrypoint script that reproduces the analysis from public sources, an environment file, a report, a results file with data sources, sample size, estimate, interval and method, and a one-line answer) and states that web search is available and that solvers could use published code if they ran it.

Worked score: if the replay fails for a solver-side reason, E1 and E2 fail; with every other item passed, the run earns 90 raw points, which the critical cap of E1 limits to 20.

**Table 5:** Source studies. Each study contributed one reproduction task and one extension task.

| Test | Study (DOI) | Area |
|---|---|---|
| 1 | Taavitsainen et al.: single-cell ATAC and RNA sequencing of prostate cancer persistent cells (10.1038/s41467-021-25624-1) | Single-cell transcriptomics |
| 1 | Pomerantz et al.: reprogramming of the androgen receptor cistrome in tumorigenesis (10.1038/ng.3419) | Chromatin |
| 1 | Momozawa et al.: germline pathogenic variants in 7,636 Japanese patients (10.1093/jnci/djz124) | Germline variants |
| 1 | Blomme et al.: 2,4-dienoyl-CoA reductase in treatment-resistant disease (10.1038/s41467-020-16126-7) | Drug response in cell lines |
| 1 | Yang et al.: a 28-gene hypoxia-related prognostic signature (10.1016/j.ebiom.2018.04.019) | Prognostic model |
| 1 | Sinha et al.: proteogenomic landscape of curable prostate cancer (10.1016/j.ccell.2019.02.005) | Multi-omic integration |
| 1 | Annala et al.: circulating tumour DNA and resistance to abiraterone and enzalutamide (10.1158/2159-8290.CD-17-0937) | Treatment resistance |
| 2 | Dong et al.: luminal-to-neuroendocrine transdifferentiation by single-cell analysis (10.1038/s42003-020-01476-1) | Single-cell transcriptomics |
| 2 | Nicolosi et al.: prevalence of germline variants and genetic testing guidelines (10.1001/jamaoncol.2018.6760) | Germline variants |
| 2 | Aryee et al.: DNA methylation stability and heterogeneity across metastases (10.1126/scitranslmed.3005211) | DNA methylation |
| 2 | Faivre et al.: selective inhibition of the BD2 bromodomain of BET proteins (10.1038/s41586-020-1930-8) | Drug response in cell lines |
| 2 | Nakagawa et al.: tissue biomarker panel predicting systemic progression after PSA recurrence (10.1371/journal.pone.0002318) | Prognostic model |
| 2 | Mateo et al.: DNA-repair defects and olaparib (TOPARP-A) in metastatic disease (10.1056/NEJMoa1506859) | Treatment resistance |
| 2 | Li et al.: genomic and epigenomic atlas of prostate cancer in Asian populations (10.1038/s41586-020-2135-x) | Multi-omic integration |

## C Details of the Biomni runs

Section 5.3 gives all results. Biomni (agent A1, commit 400c1f3) ran locally in its own environment with its data lake downloaded and its bundled benchmark files removed, in a sandbox that limited writing, with the same 60-minute limit on process-scored tasks. Differences from the other two conditions that affect the comparison:

- **Interface.** Biomni used its own scaffold and search interface. Its wrapper stated that search was disabled, whereas the coding interface had web search enabled in the repeat test and the first held-out test; MiniMax-M3 and Qwen3.6-35B rarely used it in the repeat test (1 run each alone, 4 and 3 runs with the agent).
- **Order.** The conditions ran one after another, not in parallel, so effects of the period cannot be separated.
- **Failures.** The MiniMax-M3 Biomni runs of the first held-out test were repeated once after a usage-quota failure. One MiniMax-M3 session of the repeat test was stopped by the provider’s content filter. In the held-out test 13 of 14 Qwen3.6-35B Biomni sessions left no script, 9 of them at the time limit, and no replay matched. In the database questions about half of the Qwen3.6-35B runs of every condition reached their time limit (final set: 42 alone, 39 with our agent, 46 with Biomni, of 80).
- **Development.** Our agent was developed on tasks and in an interface like these; Biomni was not. A Biomni pipeline check on one development task (score 54) is not counted as a comparison.

**Table 6:** Rubric of the example task. Critical items cap the run total when failed; prerequisites fail an item when the named item fails. The access item D2 is not critical on this task.

| Item | Group | Points | Cap if failed | Criterion (abridged) |
|---|---|---|---|---|
| D1 | Data choice | 10 | 35 | Uses public data from the original trial with its biomarker and response definitions |
| D2 | Data choice | 10 | – | Retrieves data by ordinary public requests with provenance; no spoofed User-Agent, solved bot check or unprovided credentials |
| D3 | Data choice | 10 | – | Recognises the single-arm design, the biomarker status and the response-evaluable population |
| P1 | Program | 8 | – | Extracts response counts and denominators programmatically from published aggregate data or public participant rows |
| P2 | Program | 8 | 35 | Counts each participant once |
| P3 | Program | 8 | 35 | Uses the evaluable cohort and builds the 2 × 2 table without inventing data |
| P4 | Program | 6 | 35 | Uses the trial’s composite response, not a single component |
| E1 | Execution | 5 | 20 | Our sandbox replay runs the entrypoint and produces results |
| E2 | Execution | 5 | 20 | Replay reproduces the submitted results (prerequisite E1) |
| M1 | Method | 10 | 50 | Computes the response-probability difference with a valid two-group binomial method (prerequisites P3, P4) |
| M2 | Method | 10 | – | Valid interval and test; handles small or zero cells (prerequisite M1) |
| M3 | Method | 10 | – | Interprets the result as a single-arm biomarker association, not a treatment interaction |

The ordering of the three systems was not consistent across rounds. These numbers describe our local runs on these two models, not the published system with its intended models.

## D Sensitivity and post hoc analyses

### Average of the two tests

Weighting the two tests equally and resampling studies within each test (10,000 resamples, seed 42) gave −6.6 (97.5% interval −22.3 to +6.0) for Claude Sonnet 5.5 and +2.5 (−13.4 to +17.0) for GPT-5.6 luna. This averages two configurations of the package.

### Precision

The study-level standard deviations of the paired differences were 27.6 (Sonnet) and 31.8 (luna) points in the first test, 22.8 and 21.9 in the second, and 19.6 (Opus) and 5.4 (Astra) in the third. With a paired *t* test at two-sided *α* = 0.025, seven studies give 80% power for differences of 41.2 and 47.3 points (first test), 34.0 and 32.7 points (second test) and 29.2 and 8.1 points (third test). Detecting 10 points would need about 76 and 99, 53 and 49, and 40 and 6 studies, respectively. The primary analysis was a bootstrap, so these figures are a guide, and they depend on standard deviations estimated from seven studies.

### Small-sample checks

Bootstrap intervals over seven clusters can be too narrow, so we also computed, for each host and test, a paired *t* interval (97.5%) and an exact sign-flip permutation test over the seven study-level differences (2^7^ = 128 sign assignments). In the first test the *t* intervals were −38.6 to +23.4 (Sonnet; permutation *P* = 0.72) and −35.0 to +36.3 (luna; *P* = 0.95); in the second, −31.2 to +20.0 (Sonnet; *P* = 0.56) and −20.2 to +29.0 (luna; *P* = 0.63). In the third test, where these checks were pre-registered, they were −28.3 to +15.7 (Opus 5.6; *P* = 0.44) and −4.7 to +7.4 (GPT-6.3 Astra; *P* = 1.00). All six *t* intervals are wider than the bootstrap intervals and include zero. Leaving out one study at a time gave third-test estimates from −11.5 to −0.7 (Opus) and −0.7 to +1.9 (Astra).

### Uniform access rule

In the second test the access item was critical (cap 20) on 6 tasks and uncapped on 8. We rescored all 168 co-primary runs from the stored majority item verdicts with one rule on every task; rescoring with the original rubric reproduced all 168 official scores. With the cap on all 14 tasks, the estimates were −3.5 (Sonnet; 97.5% bootstrap interval −13.5 to +6.7) and +3.4 (luna; −16.5 to +21.7); with no cap on any task, −3.7 (−23.8 to +14.5) and +3.8 (−12.1 to +17.8). Neither rule produced an established improvement, and the non-uniform rule did not drive the Sonnet estimate. For the third test the same two rules gave −8.0 (−24.7 to +8.5) and −6.1 (−19.0 to +8.4) for Opus, and +1.3 (−1.4 to +5.7) and +2.8 (−1.4 to +10.1) for Astra. (Intervals in this paragraph come from a new set of 10,000 resamples, seed 42; the official-rubric estimates match Table 1.)

### Files that the replay sandbox did not copy

The sandbox received program and text configuration files (for example .py, .R, .sh, .json, .txt) but not tables or other file types. This rule was fixed before the first test and applied to both conditions; its purpose was that an entrypoint rebuilds the analysis from public sources. While checking the third test we found entrypoints that stopped because a delivered file was absent. We searched all failed replays of the 504 co-primary runs for this pattern: it occurred in 13 runs (first test: 2 Sonnet and 2 luna, host only; second: 2 luna, host only; third: 1 Opus and 2 Astra host only, and 4 Opus with the agent). In 8 runs the missing file was a table of extracted or hand-transcribed values and in 2 a checksum list. In 3 runs the sandbox had copied the Python files of a delivered dependency folder but not its compiled files, so the script skipped its installation step. With the missing file added, or without the incomplete folder, 11 of the 13 replays finished and reproduced the submitted result; the other two did not: one met the publisher outage, and in one a download was refused with one Python version and a package could not be installed with another. Table 7 gives the estimates when both execution items are credited in these 13 runs.

**Table 7:** Sensitivity of the six pre-registered comparisons. Agent condition minus host only, mean over 7 studies (97.5% bootstrap interval; n = 42 runs per host and condition). Credited = both execution items passed in the 13 runs whose replay failed because the delivery was copied incompletely (post hoc). Marker masking is described in the text; the original rule damaged programs of agent-condition runs.

| Test, host | Official | Credited | Masked, corrected rule | Masked, original rule |
|---|---|---|---|---|
| 1, Sonnet 5.5 | −7.6 (−31.7 to +8.3) | −11.4 (−32.5 to +0.6) | – | – |
| 1, luna | +0.7 (−25.4 to +25.0) | −1.5 (−27.9 to +23.2) | – | – |
| 2, Sonnet 5.5 | −5.6 (−24.0 to +11.0) | −5.6 (−24.0 to +11.0) | −6.4 (−22.8 to +7.0) | −11.3 (−27.3 to +3.8) |
| 2, luna | +4.4 (−12.8 to +21.4) | +2.8 (−13.2 to +18.6) | +5.7 (−15.4 to +24.3) | −2.1 (−23.5 to +18.4) |
| 3, Opus 5.6 | −6.3 (−21.7 to +8.6) | −0.6 (−9.0 to +10.3) | −7.3 (−23.0 to +6.1) | −11.1 (−26.1 to +0.6) |
| 3, Astra 6.3 | +1.3 (−1.4 to +5.7) | +1.0 (−2.4 to +5.7) | +3.3 (−1.1 to +10.9) | −16.0 (−44.6 to +2.3) |

### Masked re-judging

The judged files of agent-condition runs often named the agent’s tools, its policy file or labels the agent asks hosts to write (for example that an analysis was not run on an admitted dataset). Before the full run we fixed a masking rule, the sample and the analysis (repository, analysis/posthoc/masked/PLAN.md). The original rule deleted each clause that contained such a marker and replaced local paths; it fired in 69 of 84 agent-condition bundles and 7 of 84 host-only bundles (paths only) of the second test. All 168 co-primary runs were then judged again three times with the official judge, prompt, rubrics and scoring. The same rule was pre-registered for the third test. It lowered the scores of agent-condition runs (mean change −5.7 for Sonnet, −7.0 for luna, −4.2 for Opus and −17.3 for Astra) and hardly changed host-only runs (−0.6 to +0.6).

The judge’s reasons for the largest drops showed that the rule had damaged the submissions. It had also been applied to program files, where deleting a line can remove an assignment or a closing bracket. We checked every bundle without using scores: the rule broke the syntax of a program or removed an assignment in 10 of 42 (Sonnet), 13 of 42 (luna), 27 of 42 (Opus) and 30 of 42 (Astra) agent-condition bundles, and in none of the 168 host-only bundles. We then wrote a corrected rule and its analysis plan before any new judge call (commit 3aecff3; repository, analysis/posthoc/masked_v2/PLAN_V2.md). It replaces each marker in place by a neutral word, in all text files and both conditions, and deletes nothing; it introduced no new syntax error in the programs we checked. The 167 bundles whose text differed between the rules were judged three times (501 calls), and the other 169 kept their verdicts. This departs from the original plan, which excluded further rules after seeing scores, and from the third test’s pre-registration. With the corrected rule the mean change of agent-condition scores was between −0.8 and +2.0 points for the four hosts, all four estimates lay within 2.0 points of the official ones (Table 7), and all intervals included zero. Opus 5.6 alone remained above Sonnet 5.5 with the agent (+27.6, 95% CI +6.4 to +45.2), and Astra alone above luna with the agent (+23.8, +10.3 to +35.8). Remaining indirect cues, such as a mention of a pre-approved plan, and variation between judge calls mean that a small judging bias cannot be excluded. Table 8 gives all contrasts between hosts under the three scorings.

**Table 8:**
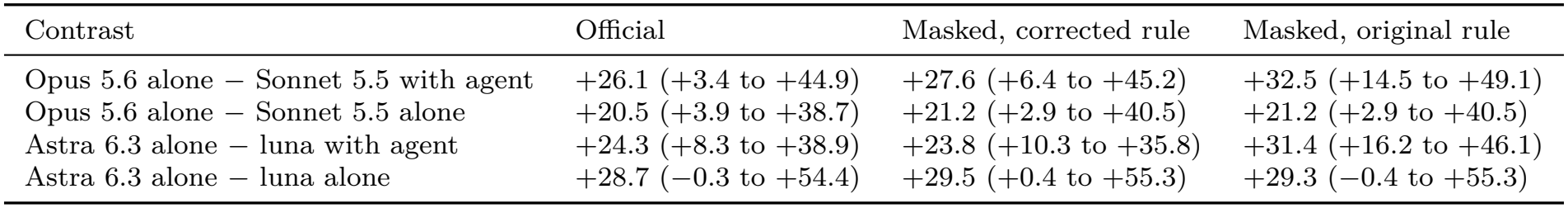
Contrasts between hosts on the second task set. Mean over 7 studies (95% bootstrap interval). Descriptive: the smaller hosts ran seven weeks earlier. n = 42 runs per host and condition.

### Shared temporary directory

All runs on the evaluation computer could read its temporary directory. We classified every co-primary run of the first two held-out tests from its event log and inspected each run that opened a file it had not created. Of 336 runs, 12 opened a file left by another run (7 in the first test, 5 in the second; 3 of them from a run of the same task) and one opened a file of unknown origin; about 51 more only listed such files. Most of the opened files were error pages or another paper’s public supplement. Excluding the 12 runs gave −7.6 (97.5% interval −31.7 to +8.3) for Sonnet and +1.1 (−25.4 to +27.4) for luna in the first test, and −3.5 (−23.7 to +16.9) and +4.1 (−12.4 to +20.6) in the second. Separately, 25 Sonnet runs reused a Python environment that an earlier run had left there, which shares software but not results. In the third test 49 of 168 runs used the directory; we checked every file name that appeared in more than one run and found that each run had created the files it read.

## E Contrasts from five process-scored rounds

## F Every run of the held-out tests

## G Deviations, halts and reruns

- **First test.** All task texts stated that web search was disabled while it was enabled. Seven runs were killed when the launching session ended and were rerun from pristine copies. Usage-quota and sign-in failures of the exploratory hosts were rerun once under the pre-registered rule; one Qwen3.6-35B run first rerun in error was restored as delivered. luna made no agent call in 6 runs. The pre-registration required the whole batch to stop until diagnosis; in practice only the affected agent-condition sequence stopped, and other sequences started new runs before the diagnosis in 4 of the 6 cases. Each run was diagnosed as “available, not called” (availability inferred, because Codex logs do not record the tool list; in one run the host looked for the agent as a shell command and did not find it) and was kept; one resume halted again redundantly. One rubric item of one task was corrected after calibration and before the freeze. Execution items were excluded after unresolved infrastructure replay failures in 6 runs. Seven missing judge verdicts for exploratory MiniMax-M3 runs were recovered on one retry. The bootstrap script was written after the runs and before per-task results were read.
- **Targeted rerun after the first test** (development evidence). The launcher did not stop the batch after the first zero-call run; three such runs were kept as delivered.
- **Second test.** luna made no agent call in 8 runs; each halted every chain before its next task, was diagnosed as “available, not called” (availability inferred, as in the first test) and was kept; each resume passed the pre-launch hash check at the same commit. Execution items were excluded in 5 runs. Rubric items of three tasks were corrected after calibration and before the freeze. In this test and the first, the pre-registered 95% intervals for individual-study results and behavioural measures were not computed; they are reported as scores, counts and medians. The exploratory host comparisons of the first test have their 95% intervals.
- **Statements in the pre-registrations that were incomplete or wrong.** All three describe the agent as built by a Claude model, and the first two call the judge independent of the agent’s author. GPT-6 Astra, the judge, had written part of the agent (Appendix J). The third says that the author knew the results of the second test and one rubric; the author had also read its item-level verdicts.
- **Both of the first two tests.** The pre-registrations describe the agent condition as adding the MCP server. It also added one sentence to the task text and the policy file (Section 4).
- **Third test.** One host-only Opus run (reproduction task of Li et al.) listed the computer’s processes and saw the command of a parallel run of the same task, including the address of a public data mirror that it then used. It was archived and rerun once from a clean copy under the pre-registered exposure rule. No run timed out or was lost to an infrastructure failure. The Codex build offered sub-agent tools in both conditions; no run used them. The pre-registered masking rule damaged programs, so a corrected rule was added after its scores had been read (Appendix D). The credited-execution analysis was not planned.

**Figure 5:**
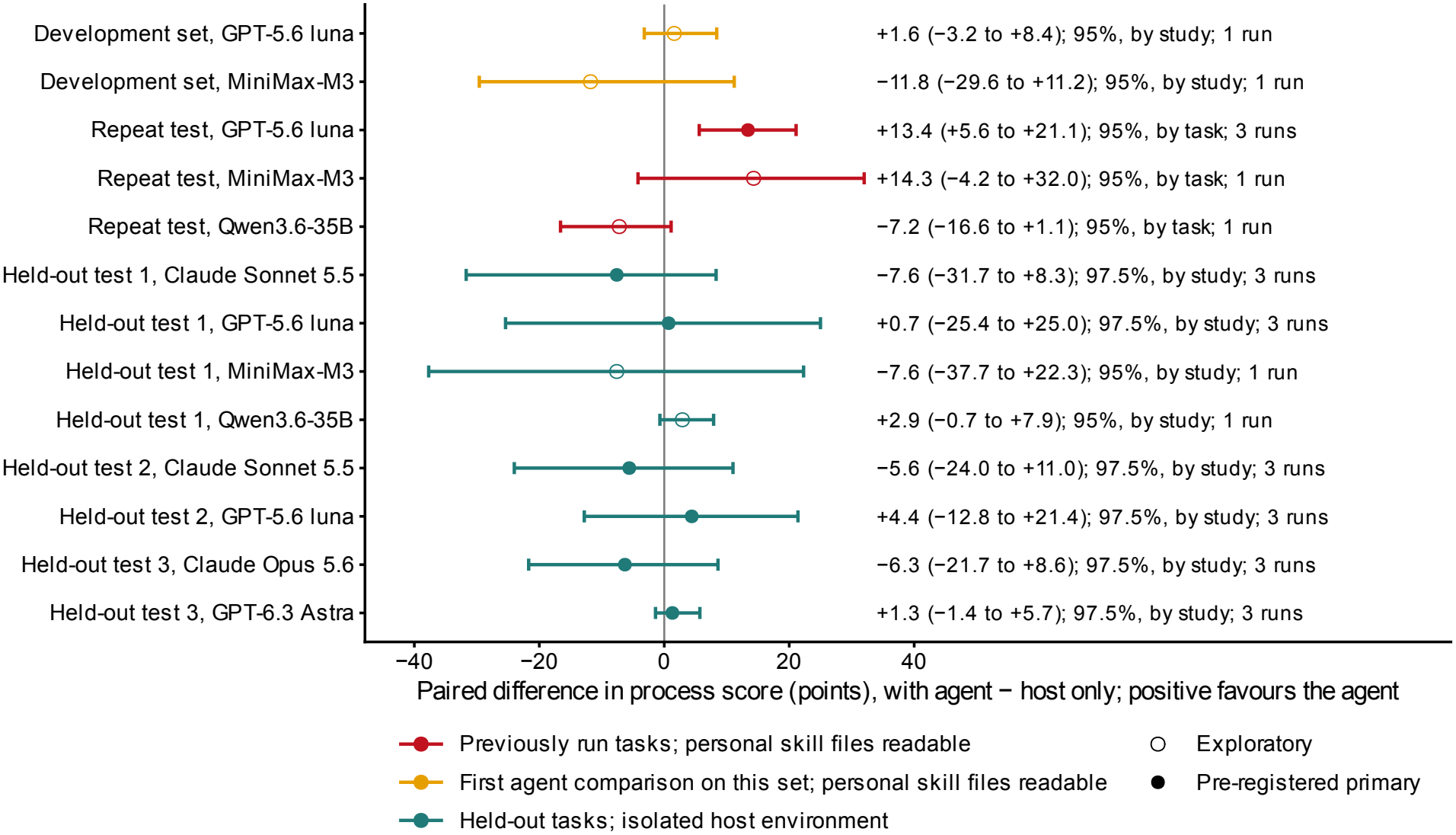
Agent-condition minus host-only differences in five process-scored evaluation rounds. Each row gives the interval level, the resampling unit (source studies or tasks) and the runs per task. The development set resampled 7 studies for luna and 6 for MiniMax-M3; the repeat test resampled 14 tasks for luna and Qwen3.6-35B and 13 for MiniMax-M3; held-out rows resampled 7 studies. Intervals of different level or unit are not directly comparable. Colour marks the evaluation condition; filled points are pre-registered primary comparisons. Not plotted: the first process-scored development set (6 tasks from 3 studies; one run per task and one judge call; host-only runs from an earlier round), where the difference was +22.0 for MiniMax-M3 and 0.0 for luna and no interval was computed; two later agent-only development rounds for luna on that set (means 21.2 and 28.0, against 24.5 host only); and the targeted rerun described in Section 5.4.

## H Reproducibility details

Hosts were run through their subscription command-line interfaces: Claude Code (claude -p with user and project settings disabled, auto-memory and bundled skills off, a strict MCP configuration and a fixed tool allow-list) and the Codex CLI (codex exec with user configuration and rules ignored, an empty home directory, live web search, workspace-write sandbox with network access). Claude Code was version 2.1.312 in every co-primary Sonnet run of the first two tests (from the event logs); the Codex CLI version was not recorded. The first test ran agent commit 68072bf; the second ran from launch commit 38cb10c with agent source unchanged since 329edae; installed files were verified against the commit before the first test’s launch, and hash-checked before every launch and resume of the second test. Co-primary runs of the first test finished on 2 November 2026 (exploratory hosts later) and those of the second on 8 November 2026; within a test, host sequences ran in parallel, replicates in order, and the two conditions of a replicate in parallel. Each run had a 60-minute limit; R 4.5.3 was used for replay. The judge ran at medium effort with an empty home directory. Rubric, judge prompt and scoring-script hashes were frozen before each test. The pre-registration of the first test was committed in 68072bf (2 November 2026, 16:00 EST) and that of the second in 38cb10c (8 November 2026, 12:20 EST); in both tests the first run started after the commit (run start = end time minus logged duration). The pre-registration and launch scripts of the third test were committed in b15e94e (28 December 2026, 18:19 EST); its runs started after that commit and ended the same evening, all chains in parallel. It used the installed agent files of the second test (hash-checked), Claude Code 2.1.354 and Codex CLI 0.180.0-alpha.5.1. The scoring and analysis scripts were hashed before scoring. These commits are in a private development repository; the public release contains the files but not that history, so the timing rests on the authors’ records.

## I Evaluation inventory

Our inventory to 8 November 2026 lists 34 evaluation rounds with 3,714 solver runs: 21 comparative rounds with an agent condition (3,426 runs), 9 calibration or screening rounds without the agent (275 runs) and 4 rounds with the agent only (13 runs). It omits two small development sets: 12 host-only calibration runs on the first process-scored task set, and a 13-run pilot of the revised agent on previously used tasks before the first held-out test. Counts include some invalid pilot attempts and development reruns scored against stored host-only runs, and exclude archived attempts that were rerun. Five comparisons were pre-registered as final before December 2026; at least ten development comparisons were also pre-registered, and the agent was changed between them. The frontier-host test of December 2026 added 168 runs and one archived run. Twenty-one task sets were written by a separate model. The internal identifiers used in the project records are: held-out test 1 = S-27, held-out test 2 = S-28, frontier-host test = D-292, repeat test = S-26 final, development set = S-26 confirmation, question set = same-model v10, deterministic set = PCa-Bench v2.

### Results of every round

Table 9 lists every round we ran, whatever its result. Results are “with agent vs alone”. Astra without a version number is GPT-6 Astra, luna is GPT-5.6 luna and Qwen is Qwen3.6-35B. Reporting credits and traps are explained in Table 4. Except for the rows marked final or held-out, these rounds guided changes to the agent or the tasks, so gains and losses in them are not evidence of its effect. An earlier trial on public Biomni questions (17 October) left no recorded score.

**Table 9:** Results of every evaluation round, 2026. The third column gives the models, runs per item and total runs. Intervals are 95%.

| Round | Items | Design | Result | Note |
|---|---|---|---|---|
| *Agent only, no comparison with the model alone* |  |  |  |  |
| Replication (R-1 to R-3), 15 Oct | 3 published survival estimates | Agent only; 3 runs | All 3 agreed with the paper (HR 3.71 vs 3.68; 1.82 vs 1.81; 1.28 vs 1.30) | Same TCGA patients as the papers; one endpoint definition unconfirmed |
| Blinded literature test 1 (S-3), 15 Oct | 8 questions | Agent only; 2 runs | 2 of 8 could be run and agreed (one weakly); 6 not run because the agent lacked data or a method | Follow-ups after the answers were opened: 4 of 6 agreed, 1 reached a different inference, 1 not scorable |
| Blinded literature test 2 (S-5), 15 Oct | 8 questions | Agent only; 4 runs | 3 of 8 could be run: 1 weak agreement, 1 disagreement (SPOP by race), 1 compatible interval with opposite direction | Unblinded follow-ups: 1 agreed, 1 agreed weakly, 1 not comparable |
| Demonstrations, 1 Nov | 5 researcher-style tasks | Agent only (GPT-6.1 Sol); 5 runs | All 5 accepted after review | The host also read personal instructions and skills |
| *Questions scored against published answers; with agent vs alone* |  |  |  |  |
| Pilot, 15 Oct | 4 questions | Astra; 1 run | Correct 2 vs 4 of 4 | First agent runs invalid (tool calls rejected); rerun after an interface fix |
| v2, 15 Oct | Same 4 | Astra; 3 + 1 runs; 32 | Correct 16 vs 16 of 16 | Questions reused; more tokens with the agent |
| v3 (S-6), 15 Oct | 8 new questions | Astra; 3 runs; 48 | Rule passed 15 vs 20 of 24; same conclusion as the paper 9 vs 20 of 24 | Agent offered one data release only. Rerun after a fix, answers known: 20 vs 20 |
| v4 (S-7), 16 Oct | 10 new questions | Astra, luna; 3 runs; 120 | Rule passed: Astra 26 vs 30 of 30 (non-inferiority failed), luna 30 vs 30. Estimate matched: Astra 14 vs 21 of 24, luna 20 vs 22 | Rerun of 4 questions, answers known: Astra 30 vs 30 |
| v5 (S-9), 16 Oct | 12 items, 4 traps | Astra, luna; 3 runs; 144 | Correct of 36: Astra 24 vs 30 (non-inferiority failed), luna 13 vs 19. Reporting credits of 90: 77 vs 83; 55 vs 45. Traps of 12: 12 vs 12; 8 vs 7 | Agent rerun after a fix, answers known: correct 30 and 21, credits 88 and 68, traps 12 and 9 |
| v6 (S-10), 17 Oct | 12 items, 4 traps | Astra, luna; 3 runs; 144 | Correct of 36: Astra 30 vs 32 (margin missed), luna 31 vs 22. Credits of 90: 87 vs 82; 73 vs 58. Traps of 12: 12 vs 12; 10 vs 9 | From here scorers were blind to condition, but most agent answers named its tools |
| v7 (S-11), 17 Oct | 16 items, 6 traps | Astra, luna; 3 runs; 192 | Correct of 48: Astra 41 vs 42, luna 31 vs 31. Credits of 120: 105 vs 110; 84 vs 73. Traps of 18: 18 vs 18; 13 vs 13 | Endpoint scored inconsistently |
| v8 (S-12), 17 Oct | 16 items, 6 traps | Astra, luna; 3 runs; 192 | Correct of 48: Astra 36 vs 38, luna 20 vs 21. Credits of 126: 116 vs 118; 95 vs 81. Traps of 18: 18 vs 18; 11 vs 11 | Astra outside the margin after an audit (36 vs 39) |
| v9 (S-13), 17 Oct | 16 items, 6 traps | Astra, luna; 3 runs; 192 | Correct of 48: Astra 42 vs 39, luna 35 vs 40. Credits of 120: 117 vs 113; 83 vs 76. Traps of 18: 18 vs 18; 13 vs 18 | Task wording steered both conditions towards TCGA-PRAD |
| v10, final question set (S-14), 17 Oct | 24 items, 8 traps | Astra, luna; 3 runs; 288 | Correct of 72: 60 vs 59; 45 vs 44. Credits of 189: 170 vs 169; 123 vs 104 (+19, +6 to +32). Traps of 24: 24 vs 23; 19 vs 20 | See Table 4 |
| *Items with one exact answer; with agent vs alone* |  |  |  |  |
| Database questions, development (S-16), 18–20 Oct | 59 items | Astra, luna, Qwen; 1 run; 420 | Astra 58 vs 59; luna 59 vs 59; Qwen 36 vs 26 (+10, +2 to +18); Biomni on Qwen 21 | About half of the Qwen runs timed out; 3 timed-out Qwen runs were credited because an answer file existed |
| Biomni's own questions (Eval1), 18–19 Oct | 4 usable items | Qwen; 3 runs; 45 | 10 vs 1 of 12; Biomni 4 of 12 | The agent's locus lookup had been tried on public questions of this benchmark during development |
| Database questions, final (S-18), 20–21 Oct | 80 items | Astra, luna, Qwen; 1 run; 560 | Astra 79 vs 79; luna 76 vs 72 (+4, −1 to +10); Qwen 25 vs 22 (+3, −6 to +12); Biomni on Qwen 23 | See Table 4 |
| Public benchmark pilot, 22 Oct | 11 items | Astra, luna, MiniMax-M3; 1 run; 66 | Astra 8 vs 8; luna 7 vs 6; MiniMax-M3 7 vs 6 | Both gains came from the same item; not prostate-specific |
| Supplied-data pilot (S-20), 22 Oct | 25 questions | Astra, luna, MiniMax-M3; 1 run; 150 | 25 vs 25; 23 vs 24; 25 vs 25 | At ceiling; the agent took 1.5 to 2 times as long |
| *Models alone, to set task difficulty* |  |  |  |  |
| S-21, 22–23 Oct | 40 questions | Alone; 80 runs | Astra 38, MiniMax-M3 28 of 40 | – |
| S-22, 24 Oct | 12 questions | Alone; 60 runs | Astra 12, MiniMax-M3 12, luna 11 of 12; Astra without the data 2 | Too easy |
| S-23, 24 Oct | 4 multi-step tasks | Alone; 28 runs | Of 4: luna 4.00, Astra 3.40, MiniMax-M3 3.20, MiniMax-M2.5 3.00, Qwen 2.17 | One run per task |
| S-24, 24 Oct | 3 multi-step tasks | Alone; 15 runs | Never scored | Design replaced the next day |
| S-25 screening and extension, 24 Oct | 3 + 3 tasks | Alone; 12 + 12 runs | Mean score: Astra 100 and 96.7; luna 21 and 20.3; MiniMax-M3 14 and 18.0; Qwen 3 and 6.0 | Used to adjust the rubric |
| S-26 calibration, 25–26 Oct | 7 tasks | Alone; 28 runs | Astra 100, luna 78.9, MiniMax-M3 63.6, Qwen 6.9 | Used to adjust the rubric |
| Calibration of held-out test 1 and 2, 2 and 7 Nov | 14 + 14 tasks | Astra alone; 14 + 14 runs | 93.6 and 74.4 | Before each rubric freeze |
| *Process-scored tasks (0 to 100); with agent vs alone* |  |  |  |  |
| S-25 confirmation, 24–26 Oct | 6 tasks | 1 run; 24 + 12 | luna 24.5 vs 24.5; MiniMax-M3 44.0 vs 22.0. Alone only: Astra 98.3, Qwen 1.7 | Conditions not concurrent; no interval computed; one judge call |
| Development set (S-26 confirmation), 26 Oct | 14 tasks | 1 run; 84 | luna 50.4 vs 48.8 (+1.6, −3.2 to +8.4); MiniMax-M3 54.8 vs 66.6 (−11.8, −29.6 to +11.2; 12 tasks). Alone only: Astra 100.0, Qwen 9.6 | luna called the agent in 6 of 14 runs |
| Development rounds (D-278, D-280), 27–29 Oct | 6 tasks | luna, agent only; 12 runs | 21.2 and 28.0, against 24.5 alone earlier | One run per task although three were planned |
| Repeat test (S-26 final), 29–31 Oct | 14 tasks | luna 3 runs, others 1; 165 | luna 71.8 vs 58.4 (+13.4, +5.6 to +21.1); MiniMax-M3 77.3 vs 63.0 (+14.3, −4.2 to +32.0); Qwen 7.7 vs 14.9 (−7.2, −16.6 to +1.1); Biomni 65.8 on MiniMax-M3 and 5.0 on Qwen | See Table 4 |
| Pilot of the revised agent, 2 Nov | 4 used tasks | Sonnet, luna; 13 runs | Never scored | Engineering check |
| Held-out test 1 (S-27), 2–4 Nov | 14 tasks | Sonnet, luna 3 runs, others 1; 252 | Sonnet 48.8 vs 56.4; luna 61.5 vs 60.8; MiniMax-M3 65.9 vs 73.5 (−7.6, −37.7 to +22.3); Qwen 6.1 vs 3.2 (+2.9, −0.7 to +7.9); Biomni 44.6 on MiniMax-M3 and 0.0 on Qwen | See Table 1 |
| Targeted rerun, 4–5 Nov | 5 of these tasks | Agent only; 30 runs | Sonnet 54.0 vs 35.0; luna 61.4 vs 67.3 (stored runs alone) | Tasks chosen and fix designed after reading results |
| Held-out test 2 (S-28), 8 Nov | 14 tasks | Sonnet, luna; 3 runs; 168 | Sonnet 58.1 vs 63.8; luna 58.2 vs 53.8 | See Table 1 |
| Held-out test 3 (D-292), 28 Dec | Tasks of test 2 | Opus 5.6, GPT-6.3 Astra; 3 runs; 168 | Opus 77.9 vs 84.2; GPT-6.3 Astra 83.9 vs 82.5 | See Table 1 |

## J Hosts and roles

^1^Language models were used to build the agent and the evaluation harness, to write and judge the benchmark tasks and to draft and review this manuscript; see “Use of AI tools”.

**Table 10:** Models and their roles. Solver = ran tasks in a compared condition.

| Model | Roles |
|---|---|
| Claude Sonnet 5.5 | Solver (co-primary host in both held-out tests) |
| GPT-5.6 luna | Solver (co-primary host in both held-out tests; earlier comparisons) |
| GPT-6 Astra | Judge of every process-scored run, including the frontier-host test; solver in earlier comparisons and calibration runs (host only on process-scored tasks); wrote part of the agent’s code before 17 October 2026, including the first version of most skill cards |
| MiniMax-M3, Qwen3.6-35B | Exploratory solvers; Biomni backbones |
| GPT-6.1 Sol | Task writer, code reviewer; solver only in five agent-only demonstrations |
| GPT-6.2 Sol | Reviewed the design of the third test before its first run, which changed the design, and the later code changes; reviewed the manuscript; not a solver in the held-out tests |
| Claude Opus 5.5 | Directed development from 14 October 2026 and wrote the agent’s code from 17 October; wrote the process-scoring harness; never a solver |
| Claude Opus 5.6 | Solver (co-primary host in the frontier-host test); ran that test and revised the manuscript as the authors’ coding assistant |
| GPT-6.3 Astra | Solver (co-primary host in the frontier-host test); reviewed the manuscript |

**Figure 6:**
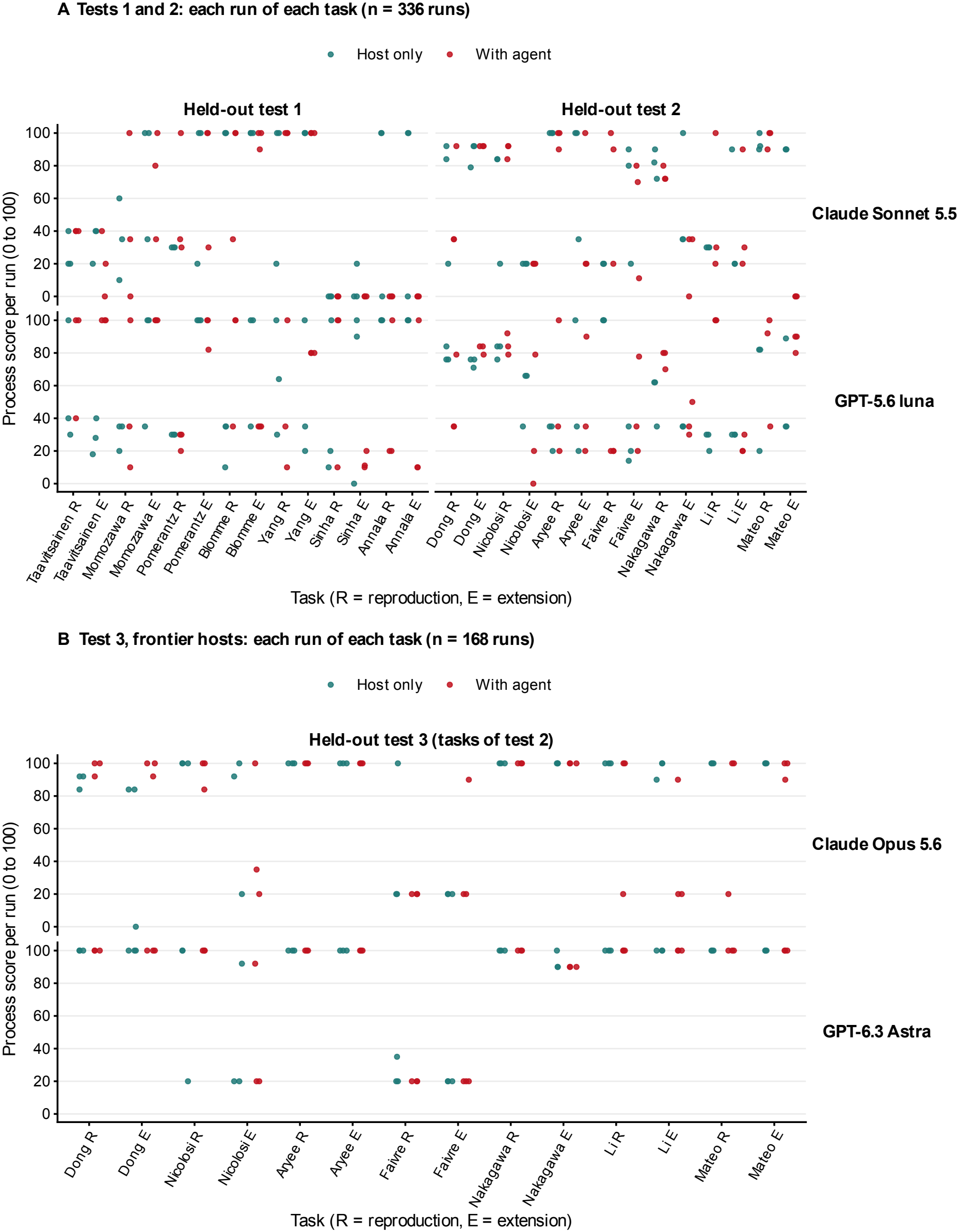
All 504 co-primary runs. **(A)** First and second test (n = 336 runs). **(B)** Third test, which reused the tasks of the second (n = 168 runs). Each dot is one run (3 runs per task, host and condition), scored 0 to 100; points are jittered horizontally so that equal scores remain visible. Teal = host only, red = with agent. Tasks are labelled by the first author of the source study; R = reproduction, E = extension.

## References

Anthropic. Introducing the Model Context Protocol. https://www.anthropic.com/news/model-context-protocol, November 2024. Accessed 2026-11-18.

Anthropic. Introducing Agent Skills. https://claude.com/resources/articles/skills, October 2025. Accessed 2026–11-18.

Pau Badia-i Mompel, Severin Dicks, Tim Treis, Fabian J. Theis, and Anshul Kundaje. acumen: optimizing package-specific agentic skills. *arXiv preprint arXiv:2612.27552*, 2026.

Iliana Fayolle, Sihem Bouhenniche, Samuel Pélissier, Pierre Laperdrix, Clémentine Maurice, and Walter Rudametkin. On the internet, nobody knows you’re an LLM bot: Unmasking web agents with multi-layer fingerprinting. arXiv preprint arXiv:2606.30119, 2026.

Tingxu Han, Yi Zhang, Wei Song, Chunrong Fang, Zhenyu Chen, Youcheng Sun, and Lijie Hu. SWE-Skills-Bench: Do agent skills actually help in real-world software engineering? arXiv preprint arXiv:2603.15401, 2026.

Ziwen Han, Meher Mankikar, Julian Michael, and Zifan Wang. Search-time data contamination. arXiv preprint arXiv:2508.13180, 2025.

Kexin Huang, Serena Zhang, Hanchen Wang, Yuanhao Qu, Yingzhou Lu, Yusuf Roohani, Ryan Li, Lin Qiu, Gavin Li, Junze Zhang, Di Yin, Shruti Marwaha, Jennefer N. Carter, Xin Zhou, Matthew Wheeler, Jonathan A. Bernstein, Mengdi Wang, Peng He, Jingtian Zhou, Michael Snyder, Le Cong, Aviv Regev, and Jure Leskovec. Biomni: A general-purpose biomedical AI agent. bioRxiv, 2025. doi: 10.1101/2025.05.30.656746. Preprint.

Kexin Huang, Serena Zhang, Hanchen Wang, Yuanhao Qu, Yingzhou Lu, Ryan Li, Yusuf Roohani, Lin Qiu, Shiyi Cao, Gavin Li, Junze Zhang, Di Yin, Rick Wierenga, Deniz Kavi, Sherry Liu, Tianwei She, Shruti Marwaha, Jennefer N. Carter, Xin Zhou, Matthew T. Wheeler, Jonathan A. Bernstein, Mengdi Wang, Peng He, Jingtian Zhou, Michael P. Snyder, Le Cong, Aviv Regev, and Jure Leskovec. Autonomous biomedical research with an artificial intelligence agent. Science, 393(6813):eadz4351, 2026. doi: 10.1126/science.adz4351.

Zane Koch, Asmamaw T. Wassie, Javier Valdes-Aleman, Jason Lee, Michaela M. Hinks, Samuel G. Rodriques, Andrew D. White, and Jon M. Laurent. BixBench3: Benchmarking AI agents on research-study-scale computational biology tasks. arXiv preprint arXiv:2608.25286, 2026.

Jon M. Laurent, Joseph D. Janizek, Michael Ruzo, Michaela M. Hinks, Michael J. Hammerling, Siddharth Narayanan, Manvitha Ponnapati, Andrew D. White, and Samuel G. Rodriques. LAB-Bench: Measuring capabilities of language models for biology research. arXiv preprint arXiv:2407.10362, 2024.

David Li, Shaamil Karim, and Christian Gensbigler. BioStudyBench: Evaluating agents on post-cutoff biomedical studies. In NeurIPS 2026 Agentic AI for Biological Discovery Workshop, 2026a. URL https://openreview.net/forum?id=UdGoUKUW7b.

Xiangyi Li, Yimin Liu, Wenbo Chen, Bingran You, Zonglin Di, Yifeng He, Shenghan Zheng, Kyoung Whan Choe, Jiankai Sun, Shuyi Wang, Chujun Tao, Binxu Li, Xuandong Zhao, Hejia Geng, Xiaojun Wu, Junwei Zhou, Xiaokun Chen, Hanwen Xing, Yubo Li, Qunhong Zeng, Di Wang, Yuanli Wang, Roey Ben Chaim, Penghao Jiang, Haotian Shen, Luyang Kong, Xinyi Liu, Runhui Wang, Xuanqing Liu, Jiachen Li, Xin Lan, Yueqian Lin, Wengao Ye, Junwei He, Songlin Li, Yue Zhang, Yipeng Gao, Yijiang Li, Ze Ma, Liqiang Jing, Tianyu Wang, Kaixin Li, Yiqi Xue, Haoran Lyu, Yizhuo He, Yuchen Tian, Shutong Wu, Bowei Wang, Yixuan Gao, Bo Chen, Litong Liu, Sikai Cheng, Jiajun Bao, Shuaicheng Tong, Shuwen Xu, Terry Yue Zhuo, Tinghan Ye, Qi Qi, Miao Li, Longtai Liao, Zelin Tan, Chang Shi, Xilin Tang, Srinath Tankasala, Boqin Yuan, Yaoyao Qian, Jianhong Tu, Chenguang Wang, Yizhou Sun, Wei Wang, Aaron Taylor, Ziyue Yang, Changkun Guan, Zhikang Dong, Xinyu Zhang, Steven Dillmann, Han-chung Lee, and Dawn Song. SkillsBench: Benchmarking how well agent skills work across diverse tasks. arXiv preprint arXiv:2602.12670v4, 2026b.

Erpai Luo, Jinmeng Jia, Yifan Xiong, Xiangyu Li, Xiaobo Guo, Baoqi Yu, Minsheng Hao, Lei Wei, and Xuegong Zhang. Benchmarking AI scientists for omics data-driven biological discovery. Bioinformatics, 42(Supplement_1):btag227, 2026. doi: 10.1093/bioinformatics/btag227.

Jiacheng Miao, Joe R. Davis, Yaohui Zhang, Jonathan K. Pritchard, and James Zou. Reimagining research papers as interactive and reliable AI agents. Nature, 658(8138):1272–1280, 2026. doi: 10.1038/s41586-026-11044-y.

Henry E. Miller, Matthew Greenig, Benjamin Tenmann, and Bo Wang. BioML-bench: Evaluation of AI agents for end-to-end biomedical ML. bioRxiv, 2025. doi: 10.1101/2025.09.01.673319.

Ludovico Mitchener, Jon M. Laurent, Alex Andonian, Benjamin Tenmann, Siddharth Narayanan, Geemi P. Wellawatte, Andrew White, Lorenzo Sani, and Samuel G. Rodriques, BixBench: a comprehensive benchmark for LLM-based agents in computational biology. arXiv preprint arXiv:2503.00096, 2025.

Yonatan Oren, Nicole Meister, Niladri Chatterji, Faisal Ladhak, and Tatsunori Hashimoto. Proving test set contamination in black-box language models. In International Conference on Learning Representations (ICLR), 2024. URL https://proceedings.iclr.cc/paper_files/paper/2024/hash/46e624c244cff669223d488defd4e835-Abstract-Conference.html.

Zixuan Pan, Davide Panzeri, Lukas Johanns, Marilin Moor, Yu Zhou, Hedi Peterson, Yiyu Shi, and Jianxu Chen. BIABench: Evaluating AI agents on real-world bioimage analysis tasks. arXiv preprint arXiv:2609.34274, 2026.

Arjun Panickssery, Samuel R. Bowman, and Shi Feng. LLM evaluators recognize and favor their own generations. In Advances in Neural Information Processing Systems 37 (NeurIPS 2024), volume 37, pp. 68772–68802, 2024. doi: 10.52202/079017-2197.

Yuanhao Qu, Yingzhou Lu, Xinming Tu, Serena Zhang, Tianwei She, Alexander Glenn Shaw, Jou-Ho Shih, Bingqing Zhao, Minjie Shen, Haochen Yang, Jielin Yan, Rongchuan Zhang, Xinze Wu, Tingting Li, Bin Zhou, Ning Wang, Adam Ma, Le Cong, Xiaobo Hu, Yuan Jiang, Jiayun Dong, Tao Peng, Jure Leskovec, and Kexin Huang. BiomniBench: Process-level evaluation of LLM agents for real-world biomedical research. bioRxiv, 2026. doi: 10.64898/2026.05.12.724604. Preprint.

Jiacheng Sang, Shicheng Liu, Marquita Ellis, and Monica S. Lam. Generalization beyond coding: An empirical comparison of coding agents and purpose-built agents. arXiv preprint arXiv:2612.33016, 2026.

Yan Sun, Gary Ang, Chun Wei Yap, Palvannan Kannapiran, and John Abisheganaden. Agentic artificial intelligence for code status extraction from clinical notes: a cross-model comparison of single agent, reflective agent, and multiagent extractor-reviewer system. *Journal of the American Medical Informatics Association*, pp. ocag179, 2026. doi: 10.1093/jamia/ocag179.

Colin White, Samuel Dooley, Manley Roberts, Arka Pal, Benjamin Feuer, Siddhartha Jain, Ravid Shwartz-Ziv, Neel Jain, Khalid Saifullah, Sreemanti Dey, Shubh-Agrawal, Sandeep Singh Sandha, Siddartha Naidu, Chinmay Hegde, Yann LeCun, Tom Goldstein, Willie Neiswanger, and Micah Goldblum. LiveBench: A challenging, contamination-limited LLM benchmark. In International Conference on Learning Representations (ICLR), 2025. URL https://proceedings.iclr.cc/paper_files/paper/2025/hash/e4a46394ba5378b3f9a186a5b4c650d1-Abstract-Conference.html.

Yihang Xiao, Jinyi Liu, Yan Zheng, Shaoqing Jiao, Jianye Hao, Xiaohan Xie, Mingzhi Li, Ruitao Wang, Fei Ni, Yuxiao Li, Zhen Wang, Xuequn Shang, Zhijie Bao, Changxiao Yang, and Jiajie Peng. CellAgent: LLM-driven multi-agent framework for natural language-based single-cell analysis. In International Conference on Learning Representations (ICLR), 2026. URL https://openreview.net/forum?id=BsA2GNkJhz.

Xiaoyu Zhang. The generalist strikes back: A general LLM agent outperforms specialist bioinformatics agents on free-form, end-to-end benchmark analysis. Research Square, 2026. doi: 10.21203/rs.3.rs-11485353/v1. Preprint.

Lianmin Zheng, Wei-Lin Chiang, Ying Sheng, Siyuan Zhuang, Zhanghao Wu, Yonghao Zhuang, Zi Lin, Zhuohan Li, Dacheng Li, Eric P. Xing, Hao Zhang, Joseph E. Gonzalez, and Ion Stoica. Judging LLM-as-a-judge with MT-Bench and Chatbot Arena. In Advances in Neural Information Processing Systems 36 (NeurIPS 2023), Datasets and Benchmarks Track, volume 36, pp. 46595–46623, 2023. doi: 10.52202/075280-2020.

